# PathwaySpectra frames pathway analysis as competitive allocation

**DOI:** 10.64898/2026.12.16.773715

**Authors:** Junhao Wang, Dafei Chai, Yifei Wang, Yue Xu, Yuting Huang, Yong Li

**Affiliations:** Center for Molecular Oncology and Cellular Therapeutics, Children’s Mercy Research Institute, Kansas City, MO 64108, USA; Department of Medicine, Dan L Duncan Comprehensive Cancer Center, Baylor College of Medicine, Houston, TX 77030, USA

**Author notes:** **Corresponding Email Addresses:** Junhao Wang or Yong Li.

## Abstract

Biological pathways share genes, and many change together between conditions, which makes them difficult to prioritize. Here we present PathwaySpectra, a method in which annotated pathways, data-driven modules and background signal compete for gene expression in a single fit. We define condition cost as how much expression differences depend on a pathway’s change, and excess return as how much its phenotype association exceeds what that change predicts across pathways in the same comparison. Compared with methods that score pathways separately, PathwaySpectra reduced crosstalk in simulations, and its estimates agreed with independent measurements of cell composition, protein levels, pathology and drug responses. Under single and combined cytokine stimulation, condition cost ranked the target pathway in the top three for seven of eight evaluations. In all six immunotherapy cohorts, IFN-γ programs were higher in responders, but excess return showed that their response associations did not exceed expectation. An IL-15 program had smaller differences than IFN-γ programs in most cohorts, but its response association exceeded expectation in five cohorts. PathwaySpectra shows which pathways change the most, which best account for expression differences and which show stronger phenotype associations than expected.

## Introduction

Connecting changes in gene expression to cellular function is a basic task in transcriptome analysis. Databases such as KEGG^1^, Reactome^2^ and MSigDB Hallmark^3^ support this task by grouping genes into sets based on known biological processes, and these sets underlie enrichment analysis^4^ and activity scoring^5,6^, two routine ways to interpret transcriptomic data. These sets overlap, as many genes participate in multiple functions. As a result, when the scores of two pathways increase together, the change may arise from the genes they share rather than from genes specific to each pathway.

Existing methods address gene overlap by adjusting enrichment statistics^7,8^ or by fitting several pathways jointly^9^. Both approaches rely on predefined gene sets, which leave many biological processes unannotated^10^. To cover these processes, other methods combine modules guided by prior knowledge with unannotated modules learned from the data^11–13^.

In group comparisons, pathways are generally prioritized when they show both substantial changes and strong phenotype associations. These criteria are harder to apply when several pathways change simultaneously. For example, in inflamed tumors, the scores of multiple immune pathways tend to be higher, and their association with treatment response may reflect immune infiltration alone. A pathway with a substantial change is expected to show a strong phenotype association. The key question is whether this association exceeds what that change alone would predict. Two pathways can show similar phenotype associations even when one changes much more than the other. Comparing each observed association with its expected value distinguishes the two pathways. An association above this expectation suggests a process that contributes to the phenotype difference beyond the main shift between groups.

Cells allocate limited resources among competing functions^14^ and face trade-offs between them. By analogy, we frame pathway analysis as an expression allocation problem. Here we present PathwaySpectra, which treats known pathways and data-driven modules as expression programs and fits them with a background term in a single non-negative model. In this model, programs compete for gene expression and partition the contributions of shared genes, yielding Shares for all known programs. Building on this joint fit, we define two metrics to prioritize pathways for follow-up. Condition cost quantifies how much the expression difference between groups depends on a pathway’s change and traces this dependence to individual genes. Excess return (α) measures how much a pathway’s phenotype association exceeds the association expected for a change of that size among the known programs in the same comparison. It is adapted from Jensen’s alpha, which compares a fund’s return with the return expected from the market^15^.

We evaluated crosstalk between overlapping pathways in controlled simulations and validated the model estimates in real datasets against independent measurements of cell composition, protein levels, pathology and drug responses. Next, we applied PathwaySpectra to cytokine stimulation, tumor and immunotherapy data and compared each program’s change with its phenotype association. The pathways that increased the most were not always those with associations above expectation.

## Results

### PathwaySpectra allocates the expression of shared genes among competing pathways

In PathwaySpectra, genes are analogous to stocks, and pathways to index funds that hold overlapping stocks. Activity corresponds to the amount invested in a fund and Share to its weight in the portfolio. Consider three pathways, P1 to P3, that all contain genes g4 and g5 (**Fig. 1a**). Rather than scoring individual pathways separately, which counts a shared change in g4 and g5 three times, PathwaySpectra combines all input gene sets into a single membership matrix, the dictionary. In one non-negative fit, the pathways compete for the expression of shared genes (**Fig. 1b**). We refer to the prior gene sets as known programs (Known). The model can also learn co-expression modules (Unknown) from the data to capture patterns that the known programs do not fully describe. A separate Background term represents the remaining baseline expression. The fit yields Activity for all programs and Shares for all known programs per sample (**Fig. 1c**). These Shares sum to 100% within a sample and can be compared across known programs.

**Fig. 1.**
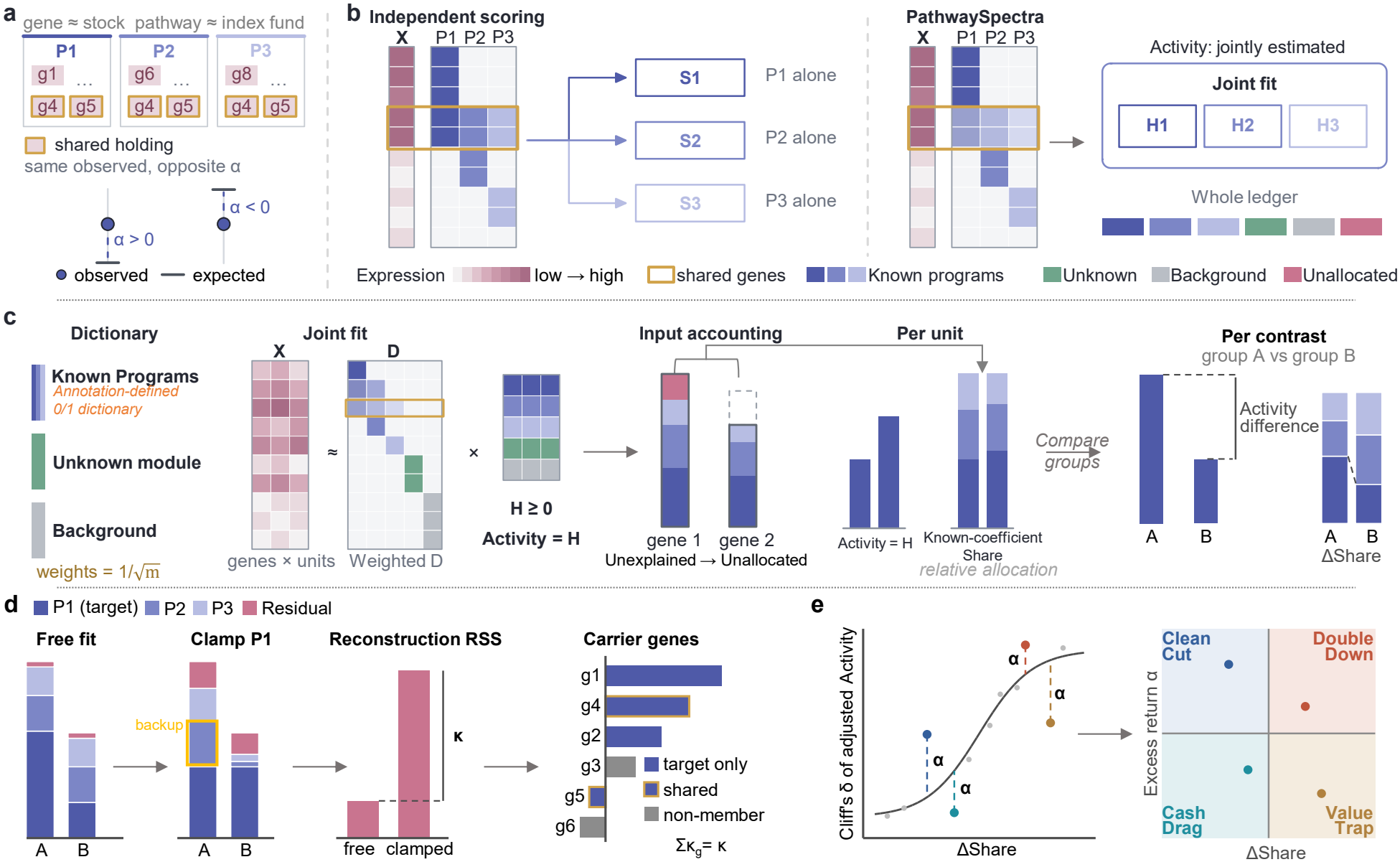
Overview of the PathwaySpectra framework. **a**, Shared genes and the expectation benchmark. Top, programs P1 to P3 share genes g4 and g5, like index funds with common holdings. Bottom, two programs with the same observed phenotype association but different expected associations have α values of opposite sign. **b**, Independent scoring of each pathway (left) and joint fitting with PathwaySpectra (right). **c**, The expression matrix X is fitted as the product of the dictionary D and the non-negative coefficient matrix H (Activity). A gene shared by m components has weight 1/√m in each, and expression left unexplained by the fit is recorded as Unallocated. Share is the Activity of a known program divided by the total Activity of all known programs in the same sample. Comparing group A and group B yields the Activity difference and ΔShare. **d**, Condition cost (κ) is the increase in the residual sum of squares after the mean Activity of P1 is constrained to be equal in the two groups (Clamp P1). Programs that account for some of the difference are backup programs. κ is split across genes (κ_g_), and the genes with the largest positive contributions are carrier genes. **e**, Left, excess return α is the observed phenotype association minus the association expected from ΔShare. The observed association is Cliff’s δ of Activity between groups after adjusting for the total Activity of known programs, and the expectation is fitted across the known programs in the same comparison (the market). Right, programs are divided into four quadrants by the signs of ΔShare and α.

When multiple pathways change in Activity, condition cost estimates how much an individual pathway contributes to the fitted expression difference between groups. To compute it for program P1, we hold its mean Activity equal across the two groups and refit all programs with the dictionary fixed, allowing backup programs such as P2 to account for some of the difference. The increase in fitting error relative to the fit without this constraint gives the condition cost (κ) of P1. Tracing this added error to individual genes identifies those with the largest positive contributions, which we call carrier genes (**Fig. 1d**).

We measure a pathway’s phenotype association as Cliff’s δ of its Activity after adjustment for the total Activity of known programs. To interpret this association, we use the known programs within a group comparison to estimate the association expected for the pathway’s change in Share (ΔShare). The observed association minus this expectation gives the excess return α. The signs of ΔShare and α define four quadrants (**Fig. 1e**). These are Double Down (Share gain, α > 0), Value Trap (Share gain, α < 0), Clean Cut (Share loss, α > 0) and Cash Drag (Share loss, α < 0). Two programs with the same observed association but different changes in Share can have α values of opposite sign (**Fig. 1a**). PathwaySpectra can be applied to bulk, single-cell or spatial transcriptomic data and requires an expression matrix, sample information and prior gene sets (**Extended Data Fig. 1**).

### Competitive allocation preserves target responses and reduces crosstalk between pathways

We tested whether competitive allocation reduces scoring crosstalk from shared genes while preserving the response of the target pathway. In time-course transcriptomes^16^ of 13 tissues from mice challenged with lipopolysaccharide (LPS), we compared PathwaySpectra estimates with those of two conventional scoring methods, GSVA^5^ and ssGSEA^17^. Across 50 Hallmark pathways, the median Spearman correlations of Activity with GSVA and ssGSEA scores were 0.81 and 0.78, respectively (**Fig. 2a**). The same fits also identified 30 co-expression modules across the 13 tissues, spanning early, intermediate and late phases. Three of the four modules that increased transiently at early time points were enriched for functions involved in the response to bacteria. Two of the four modules that increased transiently at intermediate time points were enriched for inflammatory response functions (**Fig. 2b**). Unlike the Hallmark dictionary, which has no separate gene set for the response to bacteria and does not distinguish early from late responses, the Unknown modules captured both function and timing in these data.

**Fig. 2.**
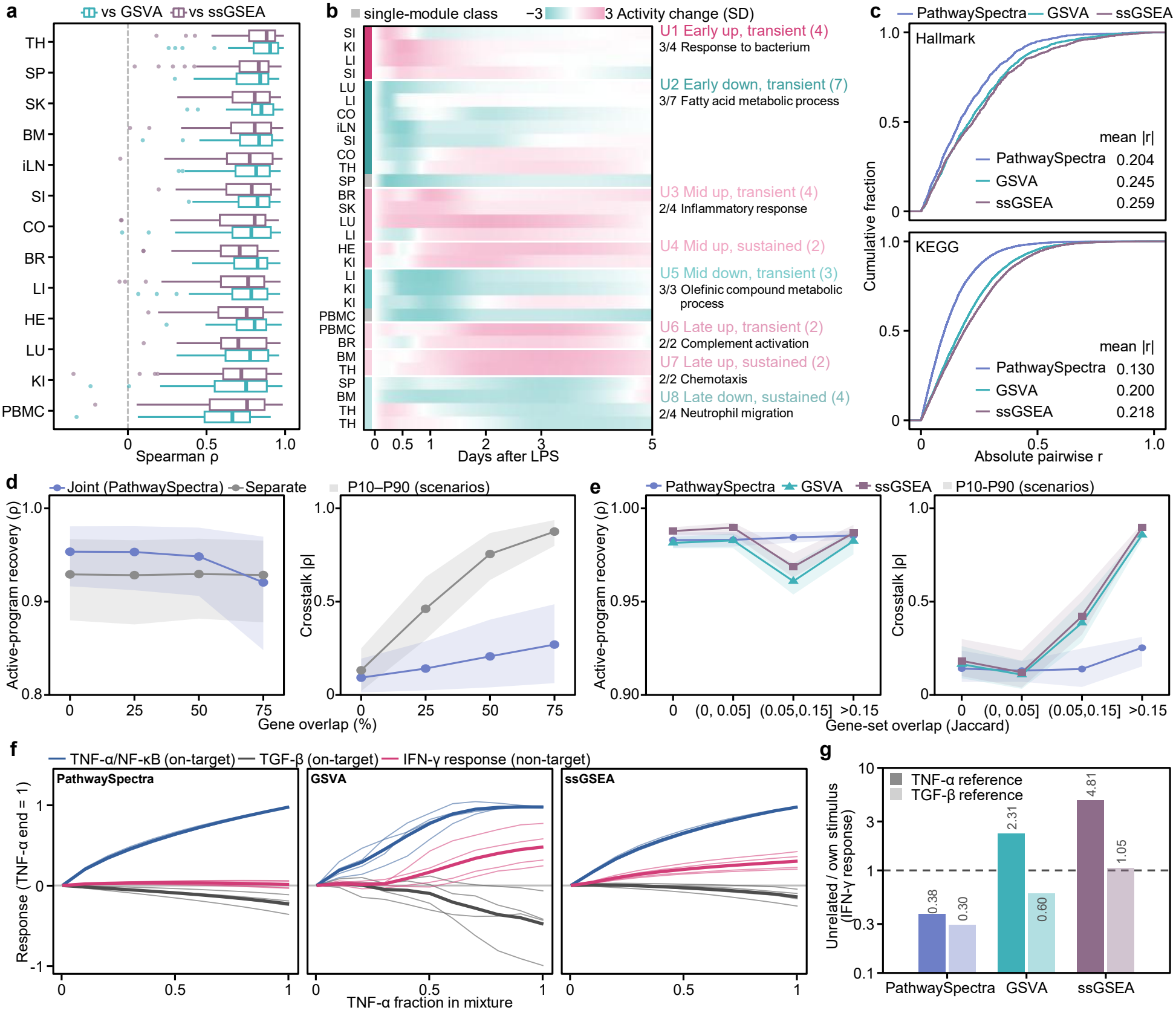
Evaluation of PathwaySpectra on LPS time-course, simulated and HEK293 mixture data. **a**, Spearman correlations of Activity with GSVA and ssGSEA scores for 50 Hallmark pathways in each of 13 tissues of LPS-challenged mice. BM (bone marrow), BR (brain), CO (colon), HE (heart), iLN (inguinal lymph node), KI (kidney), LI (liver), LU (lung), PBMC (peripheral blood mononuclear cells), SI (small intestine), SK (skin), SP (spleen), TH (thymus). **b,** Activity changes of the 30 Unknown modules relative to day 0 in the same dataset, with values between measured time points interpolated for display. Labels show the temporal class, its representative Gene Ontology biological process and the proportion of modules in that class enriched for it. **c**, Cumulative distributions of absolute Pearson correlations between pairs of pathway scores for Hallmark (top) and KEGG (bottom) pathways after pooling data from the 13 tissues. **d,** Simulation in which two pathways share genes and only one is activated. Left, Spearman correlation (ρ) between the score of the activated pathway and the activating signal. Right, |ρ| between the score of the other pathway and the same signal (crosstalk). Joint fitting (PathwaySpectra) is compared with fitting each pathway separately. **e,** The same metrics in a simulation based on Hallmark pathway memberships. In d and e, lines show means and bands span the 10th to 90th percentiles across scenarios. **f,** Score changes of three pathways after mixing expression profiles from HEK293 cells stimulated separately with TNF-α or TGF-β. For each method and sample pair, each pathway score is centered on its value at the TGF-β endpoint and divided by the absolute difference in TNF-α/NF-κB scores between the two endpoints. The target pathways correspond to those two stimuli, and the non-target pathway is the IFN-γ response, which neither stimulus targets. Thin lines show the four sample pairs and the thick line shows their mean. **g,** Change in the IFN-γ response score under unrelated stimuli divided by the change under IFN-γ stimulation (unrelated/own stimulus). The numerator is the absolute change between the two endpoints in f and the denominator is the absolute change from the reference endpoint to an IFN-γ-stimulated sample. The TNF-α and TGF-β references are shown separately, and bars shows means. Boxes in a show medians and interquartile ranges (IQR) with whiskers extending to the most extreme observations within 1.5 times the IQR.

Pathways that share genes can have correlated scores. PathwaySpectra produced lower absolute pairwise score correlations than GSVA or ssGSEA for Hallmark gene sets. The difference was even larger for KEGG gene sets (**Fig. 2c**). Under conventional scoring, pathway pairs that shared more genes tended to have more strongly correlated scores, whereas the trend was weaker for PathwaySpectra (**Extended Data Fig. 2a**). Shared genes also affected how GSVA and ssGSEA scores differed between conditions. In HEK293 cell stimulation data^18^, removing genes shared with the stimulated target pathway changed the score differences between stimulated and control cells more than removing an equal number of random genes (**Extended Data Fig. 2b**).

Correlated scores can arise when both pathways are activated. To distinguish crosstalk from joint activation, we activated only one pathway per pair in simulations. If the score of the other pathway still followed the activating signal, we counted this as crosstalk and measured it as the absolute correlation between that score and the signal. Replacing separate fitting with joint fitting, while keeping the expression data and pathway dictionary unchanged, reduced the mean crosstalk from 0.56 to 0.18. Joint fitting recovered the target response better at low and moderate overlap (**Fig. 2d**). Similarly, the multivariate linear model (MLM)^9^ showed less scoring crosstalk between pathways than the univariate linear model (ULM) (**Extended Data Fig. 2c**). A second simulation, built on actual Hallmark gene sets, compared GSVA, ssGSEA and PathwaySpectra on overlapping pathways. In highly overlapping pathway pairs, PathwaySpectra had a mean crosstalk of 0.25, compared with 0.86 for GSVA and 0.90 for ssGSEA. All three methods showed similar correlations with the input target signal (0.98 to 0.99, **Fig. 2e**). When both pathways were activated, PathwaySpectra scores remained correlated with their own input signals (**Extended Data Fig. 2d).** In pairs with more overlap, they showed less crosstalk than GSVA and ssGSEA scores after controlling for each pathway’s own signal (**Extended Data Fig. 2e**).

Next, we tested target responses and crosstalk in measured expression profiles of HEK293 cells stimulated separately with TNF-α or TGF-β, which we mixed in silico at known proportions. The Activities of the two target pathways estimated by PathwaySpectra followed the mixing proportion. As the proportion of the TNF-α-stimulated profile increased, TNF-α/NF-κB Activity increased and TGF-β signaling Activity decreased (**Fig. 2f**). We used the IFN-γ response as a non-target pathway because it was not stimulated in either profile. Relative to the change induced by IFN-γ stimulation, PathwaySpectra showed a smaller difference in the IFN-γ response score between the TNF-α and TGF-β profiles than GSVA and ssGSEA (**Fig. 2g**). PathwaySpectra Share and PROGENy^18^ also showed smaller differences than GSVA and ssGSEA (**Extended Data Fig. 2f**). Together, these results show that PathwaySpectra preserved target pathway signals and limited score changes in the non-target pathway, both in simulations and in computational mixtures of stimulated expression profiles.

### Inferred program Activities reflect cell composition and pathway changes in real samples

While the inputs and proportions are known in simulations and mixtures, the underlying signal in real samples is not. Therefore, we compared PathwaySpectra estimates with independent measurements of cell composition and with known pathway changes across biological conditions. In a Flucelvax-vaccinated blood cohort^19^ and a mass cytometry (CyTOF) blood cohort^11^, we calculated Spearman correlations between program Activities and measured cell composition. The mean correlations of PathwaySpectra in these two cohorts were 0.66 and 0.68, respectively, similar to those of published methods including xCell2^20^, PLIER^11^ and CIBERSORTx^21^ (**Fig. 3a**). Using the same cell signatures, PathwaySpectra showed mean correlations similar to those of MLM, ULM, GSVA and ssGSEA (**Extended Data Fig. 3a,b**). In single-cell data from basal cell carcinoma^22^, PathwaySpectra distinguished the eight cell types with accuracy comparable to that of AUCell^6^, clustifyr^23^, scType^24^, ssGSEA and UCell^25^ (**Fig. 3b** and **Extended Data Fig. 3c**). For seven of the eight cell types, a prespecified matching program had the highest area under the receiver operating characteristic curve (AUROC) among all PathwaySpectra programs. Macrophages were the only exception and were best distinguished by the program of the closely related monocyte lineage.

**Fig. 3.**
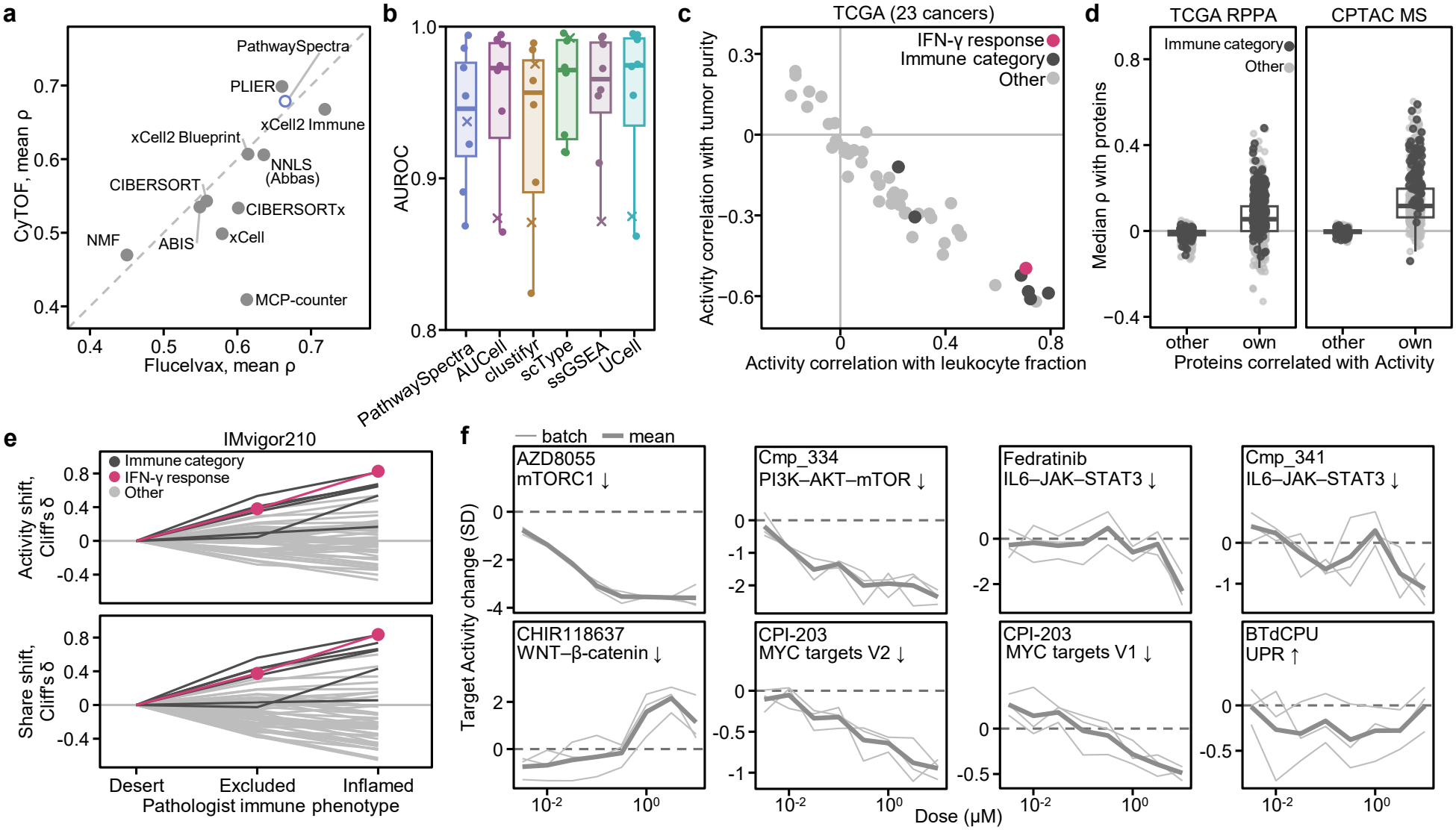
Validation of PathwaySpectra with cell composition, protein, pathology and drug data. **a**, Mean Spearman correlations between method outputs and measured cell composition in the Flucelvax vaccine cohort (7 cell types) and the mass cytometry cohort (CyTOF, 8 cell types), for PathwaySpectra and nine published methods (xCell2 with two references). **b,** AUROC for distinguishing each of 8 annotated cell types from all other cells among 52,942 cells from basal cell carcinoma samples. Each value is the highest among the prespecified matching programs. A cross indicates that a program outside the matching set matched or exceeded this value. **c,** Median Spearman correlations of pathway Activity with leukocyte fraction (8,374 patients) and tumor purity (7,661 patients) across 23 TCGA cancer types. Each point represents one pathway. **d,** Median Spearman correlations of Activity with proteins inside (own) and outside (other) the pathway, for combinations of cancer type and pathway in TCGA RPPA data and CPTAC mass spectrometry (MS) data. **e,** Differences in Activity (top) and Share (bottom) of 50 Hallmark pathways in immune-excluded (n = 113) and inflamed (n = 62) tumors relative to immune-desert tumors (n = 69) in IMvigor210, expressed as Cliff’s δ. **f,** Activity change of the target pathway relative to DMSO controls in the same batch, in units of standard deviation (SD), for eight pairs of drug and target pathway in U2OS cells. Thin lines show the 3 batches and thick lines show their mean. Boxes in b and d show medians and IQR. Whiskers span the minimum and maximum in b and extend to the most extreme observations within 1.5 times the IQR in d.

In tumor tissues, we compared immune infiltration with the Activities of the seven pathways in the Hallmark immune category, which we refer to as immune programs. Across 23 cancer types from The Cancer Genome Atlas (TCGA), all seven had positive median correlations with leukocyte fraction^26^ and negative median correlations with tumor purity^27^ (**Fig. 3c**). At the protein level, the median correlation of program Activity was higher with proteins encoded by its member genes than with other proteins in 79% of the 898 combinations of cancer type and program in TCGA reverse-phase protein array^28^ (RPPA) data and in 96% of the 500 combinations in independent mass spectrometry data from the Clinical Proteomic Tumor Analysis Consortium^29^ (CPTAC) (**Fig. 3d**). After adjustment for leukocyte fraction, seven pairs of programs and corresponding proteins or phosphoproteins were positively correlated in most cancer types (**Extended Data Fig. 3d**).

PathwaySpectra estimates also agreed with histopathological immune phenotypes and the spatial distribution of immune markers in tumor tissues. In the IMvigor210 urothelial carcinoma cohort, in which tumors were classified by immune phenotype^30^, all seven immune programs had higher Activity and Share in inflamed tumors than in immune-desert tumors (**Fig. 3e**). In 10 Visium spatial transcriptomic sections of head and neck squamous cell carcinoma^31^, the Share of the IFN-γ response was positively correlated with a T/NK marker score within every section (**Extended Data Fig. 4a,c**). Across sections, the median Share of the IFN-γ response increased with the median T/NK marker score (**Extended Data Fig. 4b**).

We further examined whether target pathway Activity changed in the expected direction. In DRUG-seq data from U2OS cells^32^, Activity changed in the expected direction in 23 of 24 comparisons at the highest dose, covering eight drug and target pathway pairs in three batches (**Extended Data Fig. 3e**). Across the full dose series of the mTOR inhibitor AZD8055, mTORC1 Activity decreased as the dose increased and began to plateau at high doses (**Fig. 3f**). Overall, PathwaySpectra estimates agreed with independent measures of cell composition, protein levels and histopathological immune phenotypes, and pathway Activity changed in the direction expected from drug action.

### Condition cost ranks changes across pathways and attributes them to genes

A single stimulus often changes several pathways simultaneously, and their Activity changes cannot be compared directly. Activity represents a program’s contribution to the fitted expression of its member genes. As a result, an identical shift in Activity corresponds to different amounts of fitted expression change, depending on pathway size and gene overlap. For a given program, dictionary and group sizes, a larger Activity difference between groups yields a larger condition cost. For a given Activity difference, the cost is usually larger for a pathway with more member genes and fewer shared genes (**Extended Data Fig. 5a**). Calculating condition cost for every program yields a ranking within a comparison.

After HEK293 cells were stimulated with TNF-α for 4 h, TNF-α/NF-κB had the highest condition cost among 50 Hallmark pathways. After stimulation with IFN-γ for 4 h, only the IFN-α response had a higher condition cost than the IFN-γ response (**Fig. 4a**). These two interferon pathways share many genes. When the IFN-γ response was constrained, its top backup was the IFN-α response. When TNF-α/NF-κB was constrained, its top backup was the inflammatory response (**Fig. 4b**). After IFN-γ stimulation of HEK293 cells, the IFN-γ target gene IRF1^33^ ranked only 15th among genes contributing to the condition cost of the IFN-γ response program. IRF1 also belongs to other pathways in this Hallmark dictionary, and these pathways can account for some of its expression change when the IFN-γ response is constrained and the model is refitted. Instead, condition cost in this fit came mainly from genes whose expression changes could not be accounted for by the other Hallmark pathways. The top two genes were APOL6 and NLRC5, which belong only to the IFN-γ response among the 50 Hallmark pathways used here (**Fig. 4c** and **Extended Data Fig. 5b**). Both genes have known roles in IFN-γ responses. IFN-γ upregulates MHC class I, and NLRC5 is required to initiate transcription of the MHC class I genes^34^. In addition, IFN-γ sensitizes cells to apoptosis triggered by Fas signaling, and APOL6, which is induced by IFN-γ, is involved in this sensitization^35^.

**Fig. 4.**
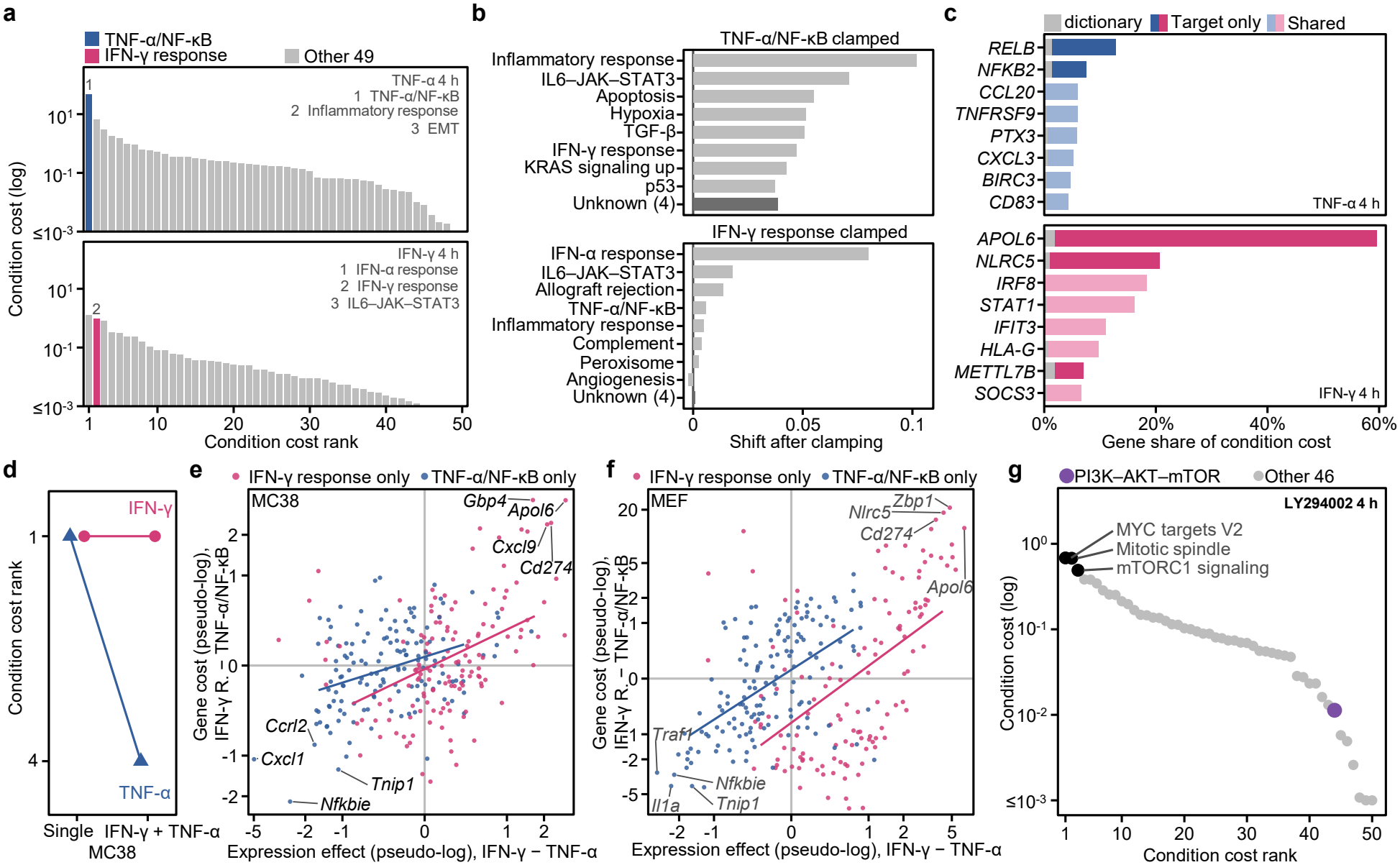
Condition cost under cytokine stimulation and drug treatment. **a**, Condition cost ranks of 50 Hallmark pathways in HEK293 cells after 4 h of stimulation with TNF-α (top) or IFN-γ (bottom). **b,** Change in the Activity difference of other programs between groups (stimulated minus control) after the target pathway is constrained, shown for the 8 known programs with the largest absolute changes and for the sum of the 4 Unknown modules. **c,** The 8 genes contributing the largest shares of condition cost (κ_g_/κ) for the two target pathways. Gray denotes the dictionary term, and the data term is dark for genes unique to the target pathway among the 50 Hallmark pathways and light for shared genes. **d,** Condition cost ranks of the two target pathways under single and combined stimulation in MC38 cells. **e,f,** Genes belonging to only the IFN-γ response or only TNF-α/NF-κB in MC38 cells after 6 h of stimulation (e) and in mouse embryonic fibroblasts (MEF) after 12 h (f). The horizontal axis shows the expression change under IFN-γ alone minus that under TNF-α alone. The vertical axis shows κ_g_ under combined stimulation when the IFN-γ response is constrained minus κ_g_ when TNF-α/NF-κB is constrained. Lines show least-squares fits for each class of genes. **g,** Condition cost ranks after HEK293 cells were treated with the PI3K inhibitor LY294002 (10 µM) for 4 h, compared with BSA controls. Black points mark the top three pathways.

Next, we asked whether both target pathways remain among the top-ranked pathways by condition cost when cells are stimulated with TNF-α and IFN-γ simultaneously. We compared single and combined stimulation in MC38 mouse colon carcinoma cells^36^ and in mouse embryonic fibroblasts^37^. In the eight evaluations across both cell types (two target pathways under single and combined stimulation), the target pathway was in the top three in seven and ranked first in five (**Extended Data Fig. 5c**). In MC38 cells, the IFN-γ response ranked first under both IFN-γ alone and combined stimulation, whereas TNF-α/NF-κB ranked first under TNF-α alone and fourth under combined stimulation (**Fig. 4d**). When TNF-α/NF-κB was constrained, its top backup under TNF-α alone was the inflammatory response, as in HEK293 cells. All five leading backup programs under TNF-α alone showed smaller increases in their Activity differences between groups when TNF-α/NF-κB was constrained under combined stimulation than under TNF-α alone (**Extended Data Fig. 5d**). To interpret individual gene contributions, we used data from single stimulation as a reference, because data from combined stimulation alone cannot show which stimulus caused a gene’s change. Among genes that belong to only one of the two target pathways, those induced more strongly by IFN-γ alone than by TNF-α alone contributed relatively more to the condition cost of the IFN-γ response under combined stimulation. Similarly, those induced more strongly by TNF-α alone were associated with a larger contribution to the condition cost of TNF-α/NF-κB (Spearman ρ = 0.34 to 0.57, **Fig. 4e,f**). For example, in both cell types, Cd274 and Apol6 were induced more strongly by IFN-γ alone and contributed more to the condition cost of the IFN-γ response, whereas Nfkbie and Tnip1 showed the opposite pattern (**Fig. 4e,f**).

While the target pathways were generally among the top-ranked pathways after cytokine stimulation, PI3K-AKT-mTOR signaling ranked 44th by condition cost in HEK293 cells treated for 4 h with the PI3K inhibitor LY294002. The top three were MYC targets V2, mitotic spindle and mTORC1 signaling (**Fig. 4g**). This low rank likely reflects the composition of the Hallmark PI3K-AKT-mTOR signaling gene set, which consists mostly of the signaling molecules themselves, such as kinases, adaptors and receptors. PI3K inhibition primarily affects their phosphorylation, whereas changes in expression occur mostly downstream, for example in mTORC1 signaling. LY294002 can also inhibit BET bromodomain proteins^38^, and BET inhibition reduces MYC transcription^39^. This possible off-target effect is consistent with MYC targets V2 ranking first. Together, these results show that condition cost ranks pathway changes within each comparison and identifies the genes that contribute most to those changes.

### Excess return α distinguishes immune pathways that gain Share in responders

Several immune pathways often gain Share together in tumors from immunotherapy responders. Neither the gain in Share nor the association with treatment response is sufficient to distinguish these pathways. Therefore, using the known programs within a comparison as the market, we asked whether each pathway’s response association was higher or lower than expected for its change in Share. In the Gide melanoma cohort^40^, the Hallmark IFN-γ response had the largest Share gain of all pathways and a strong response association (Cliff’s δ = 0.63), but this association did not exceed the expectation set by its Share gain. The IFN-γ response had an α slightly below 0 and was in the Value Trap quadrant (**Fig. 5a** and **Extended Data Fig. 6a**). IL2-STAT5 signaling was in the Double Down quadrant, with a smaller Share gain than the IFN-γ response but the highest α among the 50 pathways (**Fig. 5a**). We observed a similar pattern when we analyzed the Gide cohort with NicheNet ligand programs^41^. The IFNG ligand program had the largest Share gain and a negative α, whereas the IL12A ligand program had a smaller Share gain and the highest α (**Fig. 5b**).

**Fig. 5.**
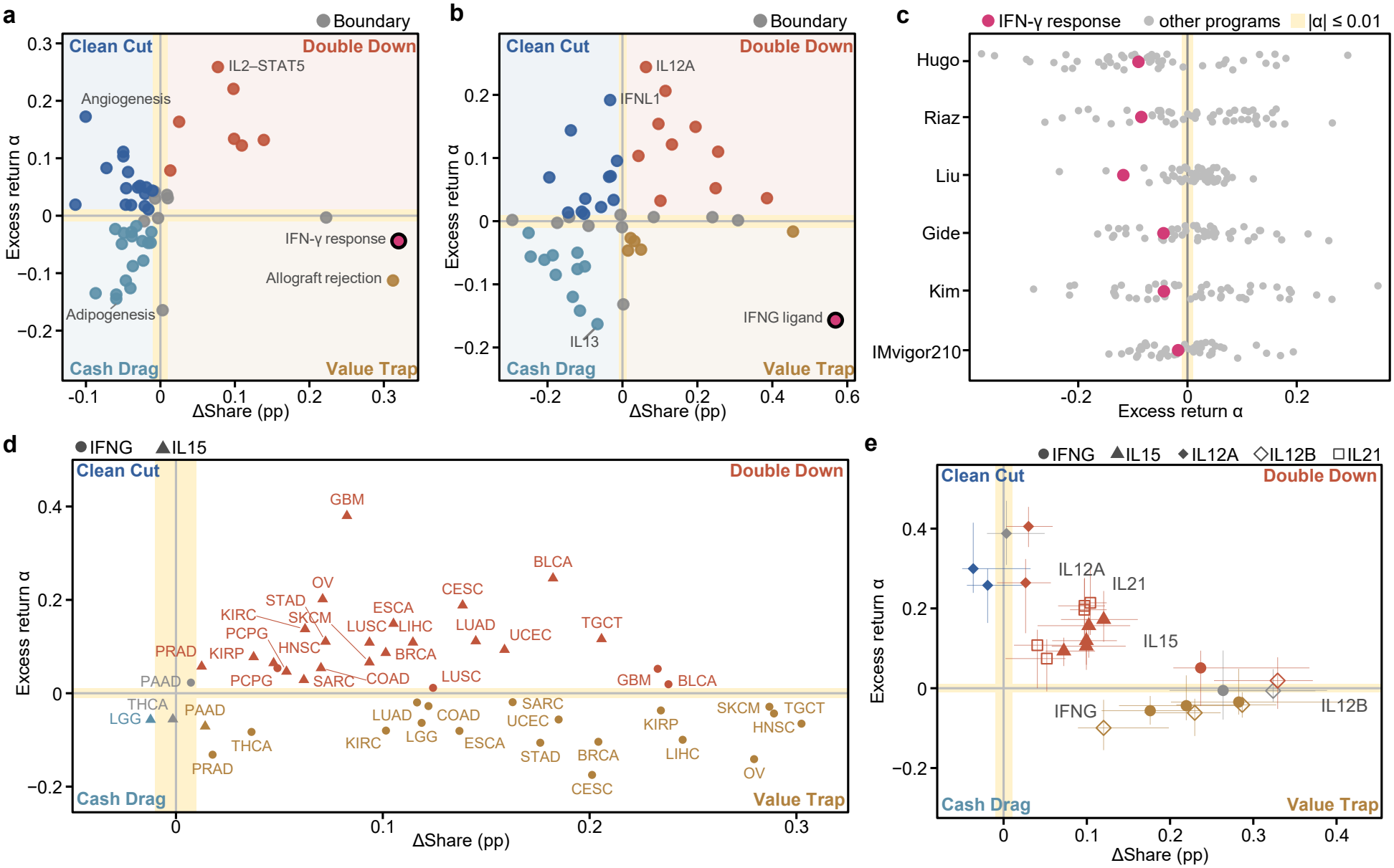
Excess return α of IFN-γ and IL15 programs in immunotherapy cohorts and TCGA. **a,b**, Quadrant plots of excess return α in the Gide melanoma cohort for 50 Hallmark pathways (**a**) and 49 NicheNet ligand programs (**b**). The IFN-γ response (a) and IFNG (b) are shown in magenta. Programs in the shaded band, with |ΔShare| ≤ 0.01 percentage points or |α| ≤ 0.01, are boundary points (gray) and are not assigned to a quadrant. **c,** α of each Hallmark pathway in 6 immunotherapy cohorts, with the IFN-γ response marked by magenta points. The numbers of responders and nonresponders were Hugo (14/12), Riaz (10/39), Liu (48/71), Gide (40/33), Kim (12/33) and IMvigor210 (68/230). All comparisons in a to c are responders relative to nonresponders. **d,** Comparison of tumors in the top and bottom thirds of PD-L1 protein expression within each of 23 TCGA cancer types (high relative to low). Each point is the NicheNet IFNG (circle) or IL15 (triangle) ligand program in one cancer type, colored by quadrant. **e,** ΔShare and α of the IFNG (circle), IL15 (triangle), IL12A (diamond), IL12B (open diamond) and IL21 (open square) ligand programs across five checkpoint measurements (PD-L1 protein and CD274, PDCD1, LAG3 and CTLA4 mRNA). Within each cancer type, tumors in the top and bottom thirds of each measurement were compared (high relative to low). Each point is the median across 23 cancer types, and error bars show IQR. Filled symbols mark programs that were in the same quadrant in more than half of the six immunotherapy cohorts, and open symbols mark those in exactly half. TNFSF10 was in the Clean Cut quadrant for all five measurements and is not shown.

We repeated the analysis in six immunotherapy cohorts^30,40,42–45^, including Gide. In each cohort, the observed response associations broadly matched the values expected from their changes in Share. The squared correlation between observed and expected values across pathways (market fit) had a median of 0.805 for the Hallmark dictionary and 0.861 for the NicheNet dictionary across the six cohorts (**Extended Data Fig. 6b**). The response associations of the Hallmark IFN-γ response and the IFNG ligand program did not exceed expectation in any cohort, including the five cohorts in which neither program had the largest Share gain (**Fig. 5c** and **Extended Data Fig. 6c**). Programs whose change in Share or α is close to zero fall into a boundary band and are not assigned to a quadrant. In IMvigor210, the α of the IFNG ligand program was negative but within this band (**Extended Data Fig. 6c**). In the NicheNet dictionary, five ligand programs (IL15, IL12A, TNFSF10, IL12B and IL21) were in the Double Down quadrant in at least half of the six cohorts, whereas no other ligand program reached this quadrant in more than two (**Extended Data Fig. 6c**).

To examine the effect of gene set choice, we replaced the Hallmark IFN-γ response gene set with each of 14 antitumor immune signatures from the literature. For all 14 signatures, the median position across the six cohorts was in the Value Trap quadrant. In 56 of the 84 comparisons (14 signatures in six cohorts), the signature gained more Share than any other pathway in that fit, and its response association did not exceed expectation in any of them (**Extended Data Fig. 6d**).

To determine whether the positions of IFNG and the five Double Down ligand programs extend beyond treatment response, we split tumors within each of 23 TCGA cancer types into high and low groups by PD-L1 protein level and first compared IFNG with IL15, the ligand program in the Double Down quadrant in five of the six cohorts. In tumors with high PD-L1, IFNG gained more Share than IL15 in most cancer types. However, IFNG had a negative α in 18 cancer types, whereas IL15 had a positive α in 20 (**Fig. 5d**). When tumors were grouped by the mRNA level of CD274, PDCD1, LAG3 or CTLA4 rather than PD-L1 protein, the median α of the IFNG ligand program remained lower than that of IL15 (**Fig. 5e**). Four of the five Double Down ligand programs had a positive median α in all five groupings. By contrast, IL12B had a Share gain comparable to that of IFNG and showed a negative median α in four groupings (**Fig. 5e**). Therefore, a large gain in Share does not always indicate a positive α.

To assess whether the same genes contributed most to the condition costs of the IFNG, IL15, IL12A, IL12B and IL21 ligand programs in different cancer types, we compared the Gide melanoma cohort and the Kim gastric cancer cohort^42^. Seven to ten of the top 15 carrier genes per program were shared between the two cohorts. In both cohorts, IDO1 contributed most to the condition cost of the IFNG ligand program. It accounted for 25% of this cost in the Gide cohort and 52% in the Kim cohort (**Extended Data Fig. 6e**).

### PathwaySpectra finds immunotherapy response signals beyond immune infiltration

The IFN-γ response gained Share in responders across the immunotherapy cohorts described above and had a higher Share in inflamed than in immune-desert tumors (**Fig. 3e**). Its association with treatment response could reflect differences in immune infiltration alone. In the IMvigor210 urothelial carcinoma cohort, which includes both immune phenotypes and treatment outcomes, we examined how the IFN-γ response was associated with infiltration and treatment response.

Inflamed and immune-desert tumors are the most and least infiltrated phenotypes. All seven immune programs had higher Shares in inflamed tumors, and the IFN-γ response showed the largest difference (**Fig. 6a**). However, among all 298 patients with response records, E2F targets and DNA repair were the pathways most strongly associated with treatment response. The association of the IFN-γ response was weaker. Across the 50 pathways, the Share difference between inflamed and immune-desert tumors showed no correlation with response association (Spearman ρ = −0.02, **Fig. 6a**). In IMvigor210, the largest Share gain with infiltration and the strongest response associations occurred in different pathways.

**Fig. 6.**
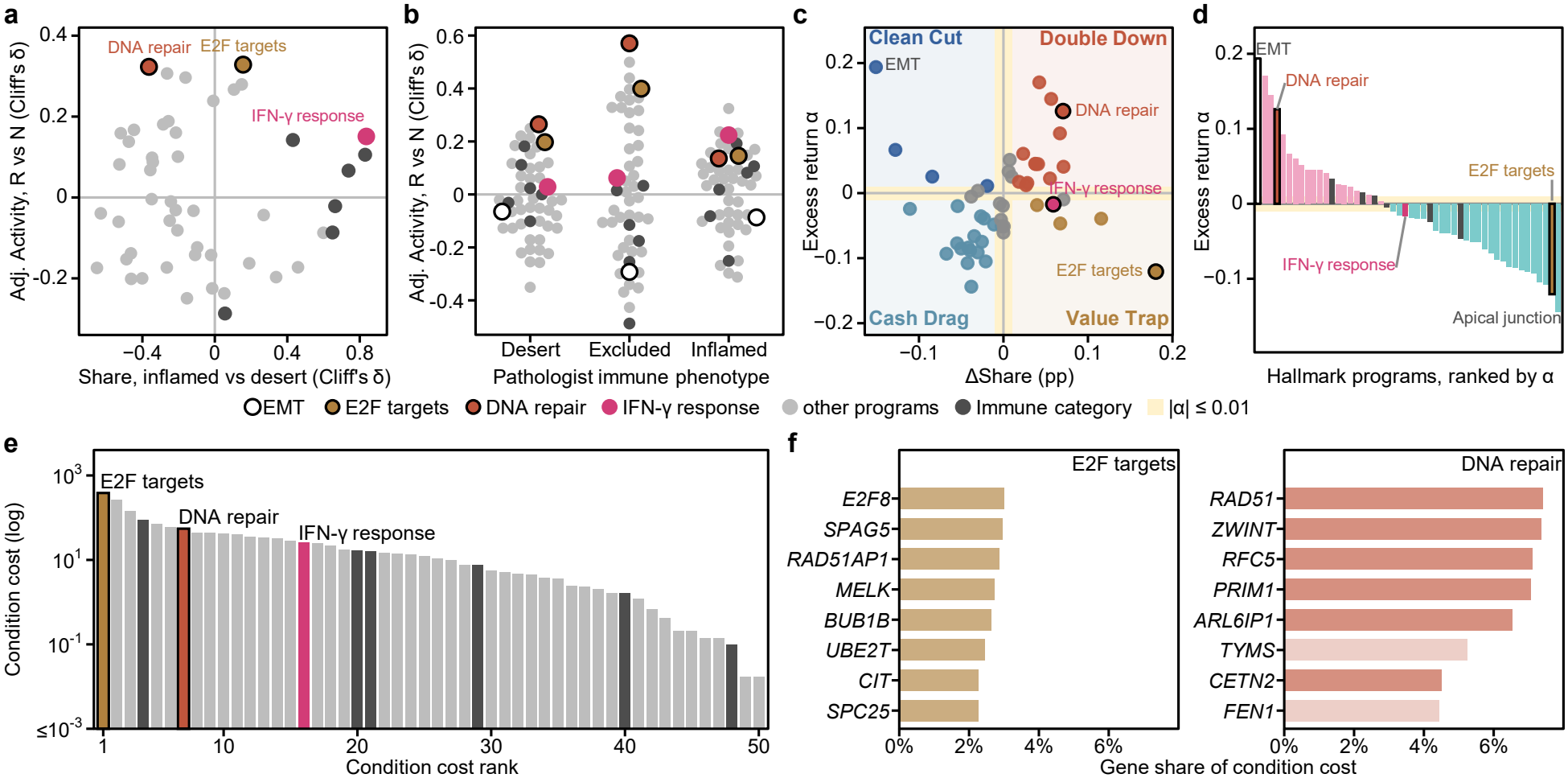
Immune infiltration, response association and condition cost of pathways in the IMvigor210 cohort. The response comparison included 298 patients with urothelial carcinoma. All response comparisons in the panels are responders (R) relative to nonresponders (N). **a,** Each point represents one Hallmark pathway. The horizontal axis shows Cliff’s δ of pathway Share in inflamed relative to immune-desert tumors. The vertical axis shows the response association, measured as Cliff’s δ of adjusted Activity. **b,** Response association of adjusted Activity (Cliff’s δ) within immune-desert (R 14/N 55), immune-excluded (R 28/N 85) and inflamed tumors (R 19/N 43). Open circles mark EMT. **c,** Quadrant plot of ΔShare and excess return α for each pathway. **d,** Bar chart of pathways ordered by α. Among pathways not individually colored, pink indicates α > 0 and cyan indicates α < 0. **e,** Condition cost ranks of the pathways. **f,** The 8 genes with the largest shares of condition cost (κ_g_/κ) in E2F targets and DNA repair. Dark shading indicates genes unique to the pathway among the 50 Hallmark pathways, and light shading indicates shared genes.

In each of the three immune phenotypes, we examined how adjusted pathway Activity related to treatment response. In both immune-excluded and immune-desert tumors, DNA repair had the strongest positive response association and E2F targets were among the top five. The IFN-γ response ranked 20th and 18th in these two phenotypes but was within the top five in inflamed tumors (**Fig. 6b**). Most patients had immune-excluded or immune-desert tumors, in which response was associated mainly with DNA repair and E2F targets.

E2F targets and DNA repair had similar response associations across all 298 patients, although E2F targets gained more Share in responders (**Fig. 6c**). Given these gains, the response association was lower than expected for E2F targets (α = −0.12) but higher than expected for DNA repair (α = +0.13). All seven immune programs were close to expectation (**Fig. 6d**). However, unlike the immune programs, DNA repair did not have a higher Share in inflamed tumors (**Fig. 6a**). These results support DNA repair as a candidate response signal beyond immune infiltration in IMvigor210.

Epithelial-mesenchymal transition (EMT) was negatively associated with response but had the highest α (**Fig. 6d**). EMT showed the largest Share loss in responders and was in the Clean Cut quadrant (**Fig. 6c**). Its α was positive because its observed association with response was less negative than expected. The association between EMT and nonresponse was strongest in immune-excluded tumors (**Fig. 6b**).

Finally, we used condition cost to identify the pathways and genes that contributed to the fitted expression difference between responders and nonresponders. Among the 50 pathways, E2F targets had the highest condition cost and DNA repair was seventh. The IFN-γ response, which showed the largest Share gain with infiltration, ranked 16th (**Fig. 6e**). The top three carrier genes of E2F targets and DNA repair have known roles in cell-cycle regulation, DNA replication and homologous recombination (**Fig. 6f**). Condition cost and excess return distinguished E2F targets and DNA repair, which had similar associations with response. E2F targets had the highest condition cost, whereas DNA repair had a response association higher than expected given its change in Share.

## Discussion

Across the datasets examined here, the pathways with the largest Share gains often differed from those whose phenotype associations exceeded expectation. Conventional pathway analyses score individual programs separately and ask whether they change between groups. Unlike these analyses, PathwaySpectra allocates the expression of shared genes across pathways in a single fit. Condition cost ranks the pathways by their contribution to the fitted expression difference between groups and traces that difference to individual genes. For known pathways in the market, α compares each pathway’s observed phenotype association with the value expected from its change in Share.

Several existing methods estimate multiple pathways jointly. Like PathwaySpectra, the multivariate regression in decoupleR^9^ and the factorization in Spectra^13^ reduce crosstalk. PLIER^11^ and Spectra^13^ reconstruct expression with programs guided by prior knowledge, and UNIFAN^12^ and starCAT^46^ use learned or predefined programs to annotate cell types and cell states. SecAct^47^ fits the signaling signatures of secreted protein jointly by ridge regression and relates the inferred activities to clinical outcome in immunotherapy cohorts. These approaches estimate program activities jointly, but they do not measure how much the fit depends on a pathway’s change between groups, nor do they relate a pathway’s phenotype association to its change in Share.

Spectral flow cytometry inspired both the name PathwaySpectra and our approach to overlapping signals. This technique separates the fluorescence of different dyes by their emission spectra and subtracts cellular autofluorescence^48^. We apply this principle to allocate gene expression among programs and background. However, in spectral flow cytometry, differences in dye brightness and antibody binding efficiency make it difficult to compare intensities across markers. As a result, researchers usually compare groups one marker at a time. By contrast, PathwaySpectra estimates all programs from the same expression data, and their Shares can be compared directly across pathways.

Condition cost can be understood in terms of substitute goods in economics. When a pathway remains in the fit with its mean Activity constrained to be equal in the two groups, pathways that share genes with it act as substitutes and account for some of the target program’s change between groups. These substitutes, or backup programs, can reflect functional redundancy because pathways that share target genes often share signaling components. For example, the top backups of the IL15 and IFNG ligand programs were IL2 and IL27 (**Extended Data Fig. 6e**). IL-2 shares the signaling receptor subunits IL-2Rβ and the common γ chain with IL-15^49,50^, and IL-27, like IFN-γ, signals through STAT1 (**Extended Data Fig. 6e**). In IL-15-deficient mice, IL-2 complexes can restore NK cell numbers^51^, and in macrophages from IFN-γ-deficient mice, IL-27 induces CIITA and MHC class II through STAT1^52^. When a pathway is selected for follow-up experiments, its top backups identify the other pathways to examine alongside it and the shared genes that cannot distinguish them.

We classify pathways of any category for follow-up by the direction of their Share change and the sign of α. In most immunotherapy cohorts, the IL15 ligand program gained Share and showed a response association above expectation, as did DNA repair in IMvigor210. These results place both in the Double Down quadrant as primary candidates. E2F targets in IMvigor210 also gained Share but were in the Value Trap quadrant because their response association did not exceed expectation. In the portfolio analogy, Value Trap pathways resemble funds whose weight has grown while their returns fall short of market expectations. By contrast, Double Down pathways, whose phenotype association exceeds the expectation set by their Share gain, resemble funds that deliver excess return. When the market expectation rises with Share gain, a pathway with both a large Share gain and a strong phenotype association can fall into the Value Trap quadrant. A pathway in this quadrant may still be required for the phenotype. For example, loss of IFN-γ signaling in tumor cells is associated with resistance to immune checkpoint blockade^53^, but across patients the response association of IFN-γ programs did not exceed expectation. Condition cost and carrier genes are well suited to assessing these Value Trap pathways, because neither depends on the market expectation.

IFN-γ-related expression signatures are among the most widely used markers of immunotherapy response^54^. The large Share gain of the IFNG ligand program, whose leading carrier gene was IDO1, is consistent with the broad induction of IFN-γ signaling during immune activation. In IMvigor210, the IFN-γ response showed the largest Share difference between inflamed and immune-desert tumors, but its association with response was low in immune-excluded and immune-desert tumors (Fig. 6a,b). This suggests that its signal in bulk tumors reflects the number of infiltrating immune cells more than the strength of IFN-γ signaling in individual cells. The IL15 and IL12A ligand programs generally gained less Share than the IFNG ligand program, but both were in the Double Down quadrant in most cohorts. IL-12 and IL-15 promote the expansion of effector lymphocytes^55,56^. The positive α of the IL15 and IL12A programs raises the question of which tumors mount stronger effector cell responses despite similar levels of inflammation. Beyond cytokine signaling, the original IMvigor210 study found that fibroblast TGF-β signaling in immune-excluded tumors was associated with nonresponse^30^. In our analysis, the negative association between EMT and treatment response was strongest in immune-excluded tumors, consistent with this finding. However, bulk tumor expression cannot identify the cell types contributing to a program’s signal.

PathwaySpectra has several limitations. Known programs cover only the processes represented in the input gene sets. In redundant dictionaries such as Gene Ontology, linearly dependent columns can prevent the fit from uniquely determining Activity or Share. Within a comparison, α describes a pathway’s deviation from the expectation set by the known pathways in the market. It does not provide a significance test for an individual pathway. If a pathway’s change in Share falls outside the range of its peers, it remains in the market, but no peer pathway constrains the expectation at that value. This is always the case for the pathways with the largest gain and the largest loss in Share in a comparison.

When several pathways change together in a comparison, the pathway with the largest change is usually prioritized. Our results suggest that this pathway is not always the most promising candidate for follow-up. We anticipate that PathwaySpectra will enable researchers to select pathways and genes for experimental validation.

## Methods

### Dictionary construction and joint fitting

PathwaySpectra fits all components of a gene-set dictionary jointly in each analysis unit. Each gene enters the fit once, even if it belongs to several programs. The dictionary has three types of binary columns. Each known program corresponds to a prior gene set, with member genes set to 1 and all other genes set to 0. Unknown modules capture co-expression patterns not covered by the prior gene sets and are learned from the training data by non-negative matrix factorization^57^ (NMF). Fitted genes outside all known programs and Unknown modules form a single Background column that accounts for broad baseline expression.

Genes shared by several components are not specific to any one of them. To lower their weight, we divide each gene’s dictionary entries by the square root of the number of components that contain it. After this scaling, the squared entries in each gene’s row sum to 1. This down-weighting is similar to TF-IDF in text retrieval^58^ as well as PADOG^7^, which down-weights genes that appear in several gene sets.

The joint fit reconstructs the log-scale expression of each analysis unit as a non-negative combination of dictionary columns. For gene g in analysis unit i, X_gi_ denotes the observed expression, D_gp_ the entry of the down-weighted dictionary for gene g in program p and H_pi_ the coefficient of program p in that unit. We estimate the program coefficients by non-negative least squares^59^,

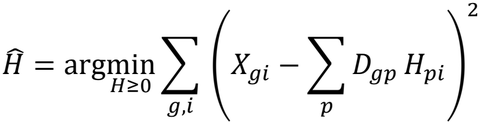

In the joint fit, only the components that contain a shared gene can contribute to its fitted expression. When the dictionary columns are linearly independent, the dictionary has full column rank and the fit gives a unique set of program coefficients for every input. Highly redundant dictionaries such as Gene Ontology^60^ often contain linearly dependent columns, in which case Activity or Share may not be uniquely determined. PathwaySpectra requires the fitted dictionary to have full column rank and raises an error if this condition is not met.

To capture co-expression patterns that the known programs represent poorly, we use NMF to learn Unknown modules. NMF is run on the union of the member genes of known programs and the most variable genes, by default the top 2,000 by variance. We exclude mitochondrial and ribosomal protein genes from module learning, but we retain them in the subsequent joint fit. The factorization rank is chosen by the singular value threshold of Gavish and Donoho^61^, which retains only components whose strength exceeds the noise level. The allowed rank ranges from 5 to the smaller of 50 and 80% of the number of analysis units. To define each module, we rank genes by loading and keep the top genes until they account for 8% of the module’s total loading, with a minimum of five core genes. A module is discarded as a duplicate when the overlap coefficient between its core genes and a known program is at least 0.15 and the hypergeometric q < 0.10 after Benjamini-Hochberg correction.

Bulk samples and spatial transcriptomic spots serve directly as analysis units. For single-cell data, similar cells within each sample are aggregated into SuperCells^62^. mcRigor^63^ removes SuperCells with excessive internal expression heterogeneity. The dictionary is learned from the SuperCells of all samples and kept fixed when all cells are projected onto it to obtain the Activity of each cell.

### Activity, Share and input accounting

The fitted coefficient H_pi_ is the Activity of program p in unit i. To compare known programs on a common scale within a dictionary, we express the Activity of each as a Share. Each program’s Activity is divided by the total Activity of known programs in the same analysis unit. Unknown modules and the Background are excluded from this total. Share is not defined when the total is zero. When two groups of samples are compared, the Share change ΔShare_p_ is defined as the difference in mean Share between the first group and the second group, in percentage points (pp).

After fitting, we partition the total input expression of each unit into contributions from each component and an unallocated remainder. For each gene in each analysis unit, we scale the component contributions down proportionally if their sum exceeds the observed expression. If the sum is lower than the observed expression, we record the difference as Unallocated. Within each unit, the four parts Known, Unknown, Background and Unallocated sum to the total input.

## Condition cost

Condition cost quantifies the part of the change in a program’s expression between groups that other programs cannot account for. Specifically, we constrain the difference in the mean Activity of the target program between the two groups to zero, refit all components so that the others can reallocate expression, and calculate the increase in fitting error. Let H^0^ denote the solution without the constraint. Contrast weights a_i_ are assigned to the two groups of samples, with +1/n₁ for each unit in the first group, −1/n₂ for each unit in the second group and 0 for all other units, where n₁ and n₂ are the numbers of units in the two groups. Imposing the constraint Σ_i_ a_i_ H_pi_ = 0 on the target program p requires its mean Activity to be equal in the two groups. The joint fit is repeated under this constraint, with non-negativity retained and the dictionary and input unchanged, to give the constrained solution H^c^. Condition cost (κ) is defined as the difference between the residual sums of squares (RSS) of the two fits, which corresponds to the extra sum of squares under a linear constraint.

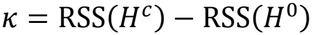

κ can be split across individual genes. κ_g_ is the change in fitting error at gene g caused by the constraint and can be positive or negative. Each gene’s contribution is expressed as κ_g_/κ. Positive contributions can sum to more than 100% because negative contributions offset part of the total. We call the genes with the largest positive contributions to the extra fitting error carrier genes. When the target program is constrained, other components can account for some of its between-group difference. To quantify how much of this difference each other component q accounts for, we calculate the signed change in its Activity difference between the two groups after the constraint is applied, Σ_i_ a_i_ (H^c^_qi_ − H⁰_qi_). Among the other known programs, the one with the largest positive change is the top backup program.

When the dictionary has full column rank and neither the unconstrained nor the constrained solution reaches the non-negativity boundary, condition cost has a closed form that shows what determines it.

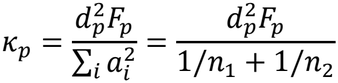

Here d_p_ is the Activity difference of the target program between the two groups without the constraint, and κ_p_ is its condition cost. F_p_ is the squared norm of the partial residual of the target program’s dictionary column. This residual is the part of the column that cannot be expressed as a linear combination of the other columns. F_p_ is determined entirely by the dictionary and measures the part of the program that other components cannot replace. For the same dictionary and group sizes, the condition cost of a program is proportional to the square of its Activity difference. F_p_ is usually larger for programs with more members and fewer genes shared with other programs. When a solution reaches the non-negativity boundary, we use the result of the constrained refit rather than the closed form.

Under the same conditions, the cost of a single gene can be decomposed into the sum of two terms,

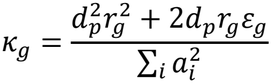

where r_g_ is the value of the partial residual above at gene g and ε_g_ = Σ_i_ a_i_ e_gi_ is the between-group difference of the unconstrained fitting residual e_gi_. For fixed contrast weights and a given d_p_, the first term (the dictionary term) depends only on the dictionary and is non-negative. The second term (the data term) depends on the data through ε_g_. Under these conditions, data terms can be positive or negative and sum to zero across genes. Among member genes of the target program that belong to no other known program or Unknown module, which have equal dictionary terms, the ranking by κ_g_ is determined entirely by the data term.

## Excess return α and quadrants

To calculate the observed phenotype association, we adjust for the total Activity of known programs, which differs between samples. Let L_i_ = log(1 + Σ_q∈Known_ H_qi_). For each program, we fit asinh(H_pi_) ∼ 1 + L_i_ across all units in the comparison and use the residuals. The asinh transformation accommodates zeros and reduces skewness. The observed phenotype association δ_p_ is defined as Cliff’s δ^64^ of the residuals in the first group relative to the second, which equals 2 × AUROC − 1.

For each group comparison, the market consists of the known programs in the dictionary that meet the criteria below. The expectation describes how strongly a program with a given Share change is usually associated with the phenotype in this market. After linearly rescaling phenotype association from [−1, 1] to [0, 1], we fit logit((δ_p_ + 1)/2) ∼ ΔShare_p_ by weighted least squares to obtain the intercept b₀ and slope b₁. The expected phenotype association is defined as E_p_ = 2σ(b₀ + b₁·ΔShare_p_) − 1, where σ is the logistic function, and the excess return is α_p_ = δ_p_ − E_p_. The fit is weighted by w_p_ = √(ΔShare_p_² + δ_p_²), with ΔShare in percentage points. Market fit is the square of the Pearson correlation between δ and E.

A program enters the market only if its coefficient is greater than 0 in at least max(10, 0.05n) units, where n is the number of units in the comparison. For programs that do not meet this criterion, we report only ΔShare and δ. When fewer than 10 units in total are included in a comparison, the expectation and α are not calculated. α is not reported for the HEK293 contrasts, each of which includes four samples. Programs with |ΔShare| ≤ 0.01 pp or |α| ≤ 0.01 fall in the boundary band. The signs of ΔShare and α assign the remaining programs to Double Down (+, +), Value Trap (+, −), Clean Cut (−, +) or Cash Drag (−, −). These labels are borrowed from financial investing.

## Public datasets and prior gene-set dictionaries

We evaluated the methods using several public datasets. We used time-course data from LPS-challenged mice^16^ and HEK293 stimulation data^18^ to compare scoring methods and assess crosstalk. We used DRUG-seq data from U2OS cells^32^ to test the direction of change in known target pathways. For the cell composition benchmarks, we used two blood cohorts with measured cell composition, a Flucelvax influenza vaccine cohort^19^ and a mass cytometry cohort^11^. We also used single-cell data from basal cell carcinoma^22^. The Flucelvax cohort included 59 participants, of whom 29 had recovered from mild COVID-19 and 30 were healthy controls. Each participant provided repeated blood samples before and after vaccination. Cell composition was measured by complete blood counts and by flow cytometry of lymphocyte subsets.

Analyses of cytokine stimulation compared four groups (control, IFN-γ, TNF-α and combined stimulation) in two datasets, MC38 mouse colon carcinoma cells^36^ and mouse embryonic fibroblasts^37^. MC38 cells were stimulated for 6 h with two samples per group. The MC38 fit also included two samples treated with coculture supernatant, which were not used in any group comparison. Fibroblasts were stimulated for 12 h with three samples per group.

We analyzed immunotherapy response in the Hugo^45^, Riaz^44^, Liu^43^, Gide^40^, Kim^42^ and IMvigor210^30^ cohorts. IMvigor210 data, including immune phenotypes, were obtained from the IMvigor210CoreBiologies^30^ package.

For pan-cancer analyses, we combined TCGA RNA expression with RPPA protein data^28^, methylation-derived leukocyte fractions^26^ and ABSOLUTE^27^ tumor purity, matched by cancer type. CPTAC^29^ provided an independent set of protein measurements by mass spectrometry. For the spatial analyses, we used one Visium section from each of 10 patients with head and neck squamous cell carcinoma^31^. Seven patients were HPV-positive and three were HPV-negative.

Known programs came from three types of gene sets. Hallmark^3^ and KEGG^1^ gene sets were obtained from msigdbr^65^. The NicheNet dictionary^41^ contains 49 ligand programs, each consisting of the 50 target genes with the highest regulatory potential for that ligand in the NicheNet ligand-target model. The model was built with nichenetr using default parameters on the human network of NicheNet version 2. Blood cell signatures came from the dataset distributed with the PLIER package^11^, comprising the IRIS and DMAP signatures and one Treg signature, 61 in total. The NK cell signatures for IL-2 stimulation and IL-15 stimulation contain identical genes, and we kept only the latter, leaving 60 signatures. Single-cell analyses of basal cell carcinoma used the cell signatures of ConsensusTME^66^.

## Data preprocessing

Each dataset was fitted separately. TCGA and CPTAC were fitted by cancer type, immunotherapy data by cohort and LPS time-course data by tissue. Unless stated otherwise, each fit used all samples analyzed within a dataset. After preprocessing, we fitted the expression model without group labels and used predefined groups for comparisons. Bulk data with raw counts (LPS time-course data, the Flucelvax vaccine cohort, HEK293, MC38 and drug perturbation data) were converted to CPM with TMM normalization in edgeR^67^. Genes in the LPS, HEK293 and DRUG-seq data were filtered with filterByExpr in edgeR. The groups were time points within each LPS tissue, combinations of stimulus and time for HEK293 and combinations of drug and dose plus one pooled DMSO group for DRUG-seq. For MC38, we retained genes with at least 1 CPM in at least 3 of 10 samples before TMM normalization. For mouse embryonic fibroblasts, we used the CPM values from the original study. Immunotherapy cohorts used TPM, converted sample by sample from FPKM for the Hugo, Riaz, Liu, Gide and Kim cohorts. Single-cell and spatial data were converted to CPM using the total counts of each analysis unit. We fitted these CPM or TPM values after log2(x + 1) transformation. For TCGA and CPTAC, we fitted the published log-transformed expression values directly. For the mass cytometry cohort, we used expression values on the scale supplied with the PLIER package. Genes with low expression were excluded from the fit. In bulk data, genes with log2(x + 1) of at least 1 in at least 2 samples were kept. For the basal cell carcinoma analysis, genes entered the joint fit if they had at least one count in at least 5% of the retained SuperCells in each of at least two samples.

### Crosstalk benchmarks in simulated data

We used two sets of simulations to test how joint fitting affects crosstalk. In the first, we fitted the same expression data twice with a fixed dictionary. The joint fit estimated the coefficients of all dictionary columns jointly. The separate fit estimated each coefficient in its own model. Each scenario contained 50 pathways, including a pair that shared genes. One pathway of the pair carried the target signal, and eight other pathways carried independent background signals. We varied the proportion of shared genes in the pair across four overlap levels (0%, 25%, 50% and 75%), with 200 scenarios per level and 180 samples per scenario. Recovery of the target response was measured by the signed Spearman correlation between the score of the activated pathway and the input signal. Crosstalk was measured by the absolute Spearman correlation between the score of the pathway that was not activated and the same signal. For comparison, the multivariate linear model (MLM) and the univariate linear model^9^ (ULM) were applied to these pathways using their 0/1 membership matrix without down-weighting of shared genes.

The second set of simulations tested whether these results hold under real pathway memberships. We simulated expression for 4,383 genes in Hallmark pathways and 1,000 synthetic background genes. In each scenario, a random 70% of the member genes of each pathway responded to the signal, with positive loadings drawn from a log-normal distribution. For each pathway pair, we randomly selected eight additional Hallmark pathways as background, each with an independent standard normal signal. The signals of all pathways were summed, multiplied by 0.7 and added to the log expected counts of the genes. Expression counts were generated from a negative binomial distribution (size = 20), with random perturbation of sequencing depth. The training set (180 samples) and the test set (120 samples) were generated in the same way but with different random seeds. We fitted PathwaySpectra on the training set and projected the test set onto the fixed dictionary. GSVA^5^ and ssGSEA^17^ scored the test set directly, keeping only gene sets with at least 10 genes. Eight pathway pairs were tested, two in each of four groups defined by Jaccard overlap (0, (0, 0.05], (0.05, 0.15] and > 0.15). Ten scenarios were generated for each pair, giving 20 scenarios per group. Within each scenario, we activated each of the two pathways in turn and averaged the two results. Simultaneous activation of both pathways was simulated in a separate set of scenarios, with the two input signals either independent or positively correlated (ρ = 0.5).

### Comparison of LPS time-course scores and classification of Unknown modules

We used the LPS time-course data to compare the methods on real data and to test whether Unknown modules capture temporal changes not covered by known programs. Correlations between the scores of different methods for the same pathway were calculated within each of the 13 tissues. For Pearson correlations between pairs of pathways, we standardized scores within each tissue before pooling all tissues. Hallmark fits of the 13 tissues identified 30 Unknown modules in total. For each module, we calculated mean Activity on days 0, 0.25, 0.5, 1, 2, 3 and 5. We subtracted the day 0 mean from each value and divided by the standard deviation of module Activity across all samples from that tissue. The measured day with the largest absolute change from day 0 was taken as the peak day. Modules whose largest absolute change was less than 1 standard deviation were classified as flat. For the other modules, the sign of the change on the peak day defined the pattern as increasing or decreasing. The peak day defined the timing as early (0.25 to 0.5 days), intermediate (1 to 2 days) or late (3 to 5 days). A module was transient if its mean Activity returned to within 0.5 standard deviations of the day 0 value at a later time point. The other modules were sustained. This procedure divided the 30 modules into 10 classes. For classes with several modules, we labeled each class with a representative Gene Ontology^60^ biological process term if it was enriched in at least 2 modules (q < 0.05 after Benjamini-Hochberg correction).

### Removal of shared genes and linear mixing of expression profiles

To test whether a pathway score depended on genes shared with the stimulated target pathway, we removed these genes from each pathway with at least 10 shared genes in the HEK293 data. We compared the score difference between stimulated and control samples before and after removal. As a control, we repeated the comparison 200 times, each time removing the same number of genes randomly selected from the other members of that pathway.

To test target responses and crosstalk, we combined expression profiles from different treatments in silico at known proportions. Gene filtering with filterByExpr and dictionary training used only the 17 HEK293 training samples, and the held-out samples were restricted to the retained genes. Using the six held-out 4 h samples (two each stimulated with TNF-α, TGF-β and IFN-γ), we mixed each TNF-α endpoint with each TGF-β endpoint on the linear scale of TMM-normalized CPM, varying the TNF-α fraction from 0 to 1 in steps of 0.1 to give four mixing curves. The mixtures were transformed to log2(CPM + 1) and projected onto the fixed dictionary. Any change in the IFN-γ response along a mixing curve was treated as crosstalk, because neither endpoint was stimulated with IFN-γ. We measured this crosstalk as a ratio. The numerator was the absolute change in the IFN-γ response score between the two ends of a mixing curve. The denominator was the absolute change in that score from the reference endpoint to an IFN-γ-stimulated sample. We used the TNF-α and TGF-β endpoints as separate references. For each reference, we paired each of the four mixing curves with two IFN-γ-stimulated samples and averaged the resulting eight ratios. The comparison methods GSVA, ssGSEA and PROGENy^18^ all took log_2_(CPM + 1) as input. GSVA and ssGSEA used the same 50 Hallmark gene sets, and GSVA scored the 23 original samples together with all mixed profiles. PROGENy scores used the top 500 genes of each pathway in the human model. The 14 PROGENy pathways were scored jointly with the MLM of decoupleR^9^ , with JAK-STAT corresponding to the IFN-γ response. The condition cost analysis was based on the fit of all 23 HEK293 samples.

### Cell composition benchmarks

In the two blood datasets, we evaluated how accurately the outputs of each method reflected the measured cell composition. We followed the evaluation scheme of PLIER, because the outputs of different methods do not always match the measured cell types one to one. For each method and cell type, we selected the output with the highest signed Spearman correlation with the measured level and averaged these correlations across cell types. The outputs of PathwaySpectra were the Activities of the known programs. The methods compared were ABIS^68^, CIBERSORT^69^, CIBERSORTx^21^, MCP-counter^70^, NMF^57^, NNLS with the Abbas signatures^71^, PLIER^11^, xCell^72^ and xCell2^20^. xCell2 was run with the Blueprint and Immune references separately. The same rule was applied to MLM, ULM, GSVA and ssGSEA, which were given the blood cell signatures used by PathwaySpectra.

We fitted the basal cell carcinoma data with the single-cell procedure described above. For each method, we calculated program AUROCs with cells of one annotated type as the positive class and all remaining cells as the negative class. We prespecified the matching ConsensusTME programs for each of the eight cell types. A program could match at most one cell type, and a cell type could have several matching programs. We report the highest AUROC among the matching programs and indicate whether a program outside that set reached the overall maximum. The comparison methods were AUCell^6^, clustifyr^23^, scType^24^, ssGSEA^17^ and UCell^25^.

### Validation with protein, tumor purity and immune phenotype

To assess how closely Activity agreed with measurements other than RNA, we used DNA methylation estimates of leukocyte fraction, copy number estimates of tumor purity and protein abundance measured by RPPA or mass spectrometry. In the IMvigor210 cohort, we also used the immune phenotypes that the original study assigned from the distribution of CD8⁺ T cells assessed by immunohistochemistry^30^. Correlations of Activity with leukocyte fraction, tumor purity and protein expression were calculated within each cancer type and summarized across cancer types, with TCGA restricted to primary tumors. For each pathway, we separated proteins encoded by its member genes from all other measured proteins. For each combination of cancer type and pathway, we calculated the median Spearman correlation of Activity with each of the two classes of proteins. For seven prespecified pairs of a pathway and a protein or phosphoprotein, we also calculated partial correlations after adjusting for leukocyte fraction. Immune programs are the seven pathways assigned to the immune category in the original Hallmark study^3^.

### Validation of target pathway response direction under drug perturbation

We used the drug perturbation data to test whether Activity changes in the direction expected from the drug target. We pooled treated wells in groups of nine to form each analysis unit and combined the DMSO wells from each batch into a single control. We used target annotations for the seven compounds from the original study^32^ to assign Hallmark target pathways and expected directions of change. For five compounds, the target pathway is the Hallmark set named for the signaling pathway of the annotated target. For the other two, we used the transcriptional response pathway downstream of the target, namely MYC targets V1 and V2 for CPI-203 (a BRD4 inhibitor) and the unfolded protein response for BTdCPU (an HRI activator). For each target pathway, we calculated the Activity change relative to the DMSO control from the same batch and divided it by the standard deviation of pathway Activity across all analysis units.

### Condition cost under single and combined stimulation

We fitted the MC38 and mouse embryonic fibroblast datasets separately and compared the condition cost of the target pathways under single and combined stimulation. In both datasets and in HEK293, each contrast compared a stimulation group with its control, with stimulation as the first group. To test whether gene costs under combined stimulation tracked the expression responses to each stimulus alone, we examined genes belonging to only one of the two target pathways, the IFN-γ response or TNF-α/NF-κB, and computed two differences for each gene. The first was the expression change under IFN-γ alone minus the change under TNF-α alone. For each stimulus, expression change was the difference in mean log2(CPM + 1) between stimulated and control samples. The second was the gene cost (κ_g_) under combined stimulation when the IFN-γ response was constrained minus that when TNF-α/NF-κB was constrained. We calculated the Spearman correlation between the two differences for each of the two classes of genes.

### Immunotherapy response analysis and signature replacement

In each of the six immunotherapy cohorts, we compared responders with nonresponders, taking responders as the first group. Only pretreatment tumor samples with evaluable response were included. Complete or partial response was defined as response, and stable or progressive disease as nonresponse. Mixed responses in the Liu cohort were excluded. The original Gide study counted stable disease lasting more than 6 months as response. We classified it as nonresponse, as in the other cohorts. To test whether the results for the IFN-γ response are specific to the Hallmark gene set, we replaced the IFN-γ response in the Hallmark dictionary with each of 14 antitumor immune signatures from 16 publications^54,73–87^, keeping the other 49 pathways unchanged. After each replacement, we refitted all six cohorts and recalculated α. For signatures published with gene weights, we used the member genes without their weights. We used one random set of 18 genes as a control, matching the size of the Ayers 18-gene signature^54^.

For the comparison of carrier genes between the Gide and Kim cohorts, backup programs were restricted to known programs. In IMvigor210, we applied the Activity adjustment described above to each program across all 298 patients with response records. Among the 244 patients with an annotated immune phenotype, we compared the adjusted Activity residuals of responders and nonresponders within each phenotype using Cliff’s δ.

### α analysis of TCGA pan-cancer checkpoint groups

To examine α outside comparisons of treatment response, we grouped primary tumors within each of 23 TCGA cancer types by the expression level of immune checkpoint molecules. Within each cancer type, tumors in the top third for a given molecule were compared with those in the bottom third, with the high group as the first group. The molecules used for grouping were PD-L1 protein measured by RPPA and the mRNA of CD274, PDCD1, LAG3 and CTLA4. Phenotype associations, expectations and α were calculated as for the immunotherapy cohorts.

### Association of Share with T/NK infiltration in spatial transcriptomics

To test whether the Share of the IFN-γ response is consistent with the spatial distribution of T cells and NK cells, we pooled all spots across the 10 sections into a single fit with the Hallmark pathways as known programs. The T/NK marker score was calculated from 11 genes that do not belong to the Hallmark IFN-γ response (CD3D, CD3E, TRAC, CD8A, NKG7, GNLY, PRF1, GZMB, GZMH, CTSW and FGFBP2). The score of each spot was the mean log2(CPM + 1) of these genes. Within each section, we calculated the Spearman correlation between the Share of each pathway and the marker score across all spots. Across sections, we compared the median Share of the IFN-γ response in each section with the median marker score. When calculating these two medians, we excluded the 5% of spots with the lowest total Activity of known programs in each section.

## Statistics and software

Differences between groups were measured by Cliff’s δ, and correlations were Spearman rank correlations unless stated otherwise. We assessed the stability of α by checking whether its sign remained consistent across cohorts or cancer types. All statistical analyses were performed in R 4.3.1. The main packages and versions were decoupleR 2.9.7, edgeR 3.42.4, GSVA 1.48.3, msigdbr 7.5.1, nichenetr 2.2.0, PLIER 0.99.0, pracma 2.4.2, progeny 1.17.3, RcppPlanc^88^ 2.0.3, Seurat^89^ 5.3.0, SuperCell 1.0 and mcRigor 1.0. All analyses reported in this study can be run on a laptop with an Intel Core i5-12450H processor and 32 GB of RAM.

## Use of AI tools

We used ChatGPT (OpenAI) and Claude (Anthropic) to help develop, refactor and debug PathwaySpectra. Both tools also assisted with polishing the manuscript. In preparing the accompanying tutorial, we tested its AI-assistant prompts with the free versions of ChatGPT (OpenAI), Claude (Anthropic), Gemini (Google), DeepSeek (DeepSeek), GLM (Z.ai) and Doubao (ByteDance). We reviewed all AI-assisted work and validated each resulting code change.

## Data and code availability Data availability

The mouse LPS time-course data (GSE224127), HEK293 stimulation data (GSE97979), drug perturbation data (GSE176150) and basal cell carcinoma single-cell data (GSE123813) are available from GEO. GEO also holds the Flucelvax vaccine cohort (GSE194378), the mass cytometry cohort (GSE130824), the MC38 cell data (GSE112252) and the mouse embryonic fibroblast data (GSE224755). Gene counts and blood cell measurements for the Flucelvax cohort are deposited in Zenodo (DOI 10.5281/zenodo.7566484). For the mass cytometry cohort, expression values and measured cell composition were taken from the PLIER package. We used gene counts from recount3 for the HEK293 and MC38 data (projects SRP104287 and SRP136332). Among the immunotherapy cohorts, the Hugo and Riaz data are available under GSE78220 and GSE91061, and the Gide and Kim data under PRJEB23709 and PRJEB25780. Processed expression and clinical tables for these cohorts and the Liu cohort were obtained from the TIGER database^90^. Raw sequencing data for the Liu cohort are registered in dbGaP under phs000452. IMvigor210 data were obtained from the IMvigor210CoreBiologies package. The head and neck squamous cell carcinoma Visium data are deposited in Zenodo (DOI 10.5281/zenodo.14284038), as is the NicheNet version 2 network (DOI 10.5281/zenodo.7074291). TCGA RNA expression was obtained from the TCGA Hub of UCSC Xena^91^ (HiSeqV2 matrix, version of October 13, 2017), and RPPA data from the Pan-Cancer Atlas Hub of UCSC Xena (version of December 29, 2016). Leukocyte fraction and ABSOLUTE purity were taken from the PanImmune and PanCanAtlas data tables released by the GDC, respectively. CPTAC protein abundance and matched RNA expression are deposited in Zenodo (DOI 10.5281/zenodo.8212665).

## Code availability

PathwaySpectra is released as an R source package with a tutorial (https://github.com/JH-42/PathwaySpectra).

## Acknowledgments

We thank the attendees at the AACR Annual Meeting 2026 who offered suggestions for improving PathwaySpectra.

## Author contributions

J.W. designed the study, implemented the software, performed the analyses and wrote the original draft. D.C. tested PathwaySpectra and its tutorial prompts with DeepSeek, GLM and Doubao, improved the Chinese tutorial and revised the manuscript. Y.W. identified relevant studies and revised the manuscript. Y.X. revised the manuscript and advised on figure design. Y.H. proposed adapting Jensen’s alpha to pathway analysis. Y.L. supervised the study, provided resources and revised the manuscript.

## Extended Data Figure legends

**Extended Data Fig. 1.**
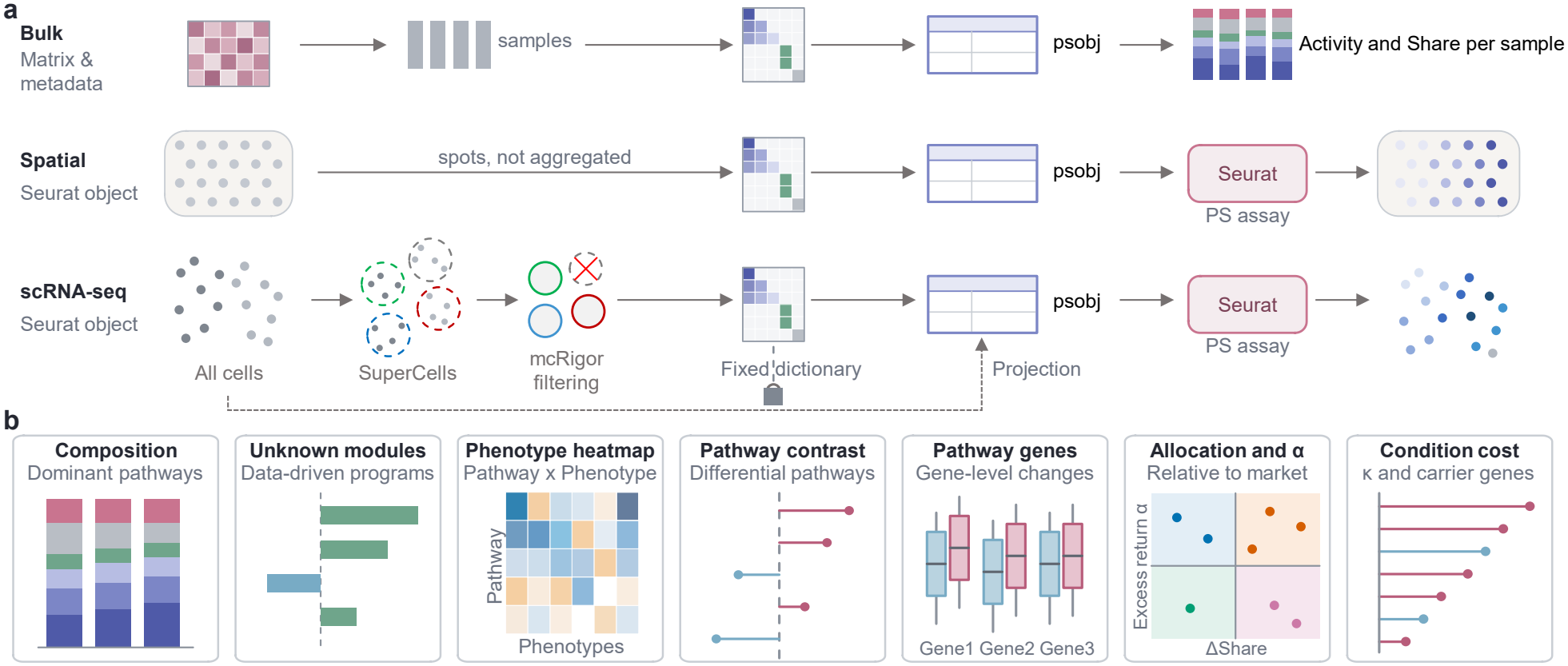
Inputs, workflow and outputs of the PathwaySpectra software. **a**, Bulk, spatial transcriptomic and single-cell data are processed with the same fitting workflow. Bulk data are analyzed per sample and spatial data per spot. Single-cell data are first aggregated into SuperCells and filtered with mcRigor. The dictionary is learned on the filtered SuperCells and fixed, and all cells are projected onto it. Result objects (psobj) for spatial and single-cell data can be written back to Seurat objects (PS assay). **b,** Plots produced from the result object.

**Extended Data Fig. 2.**
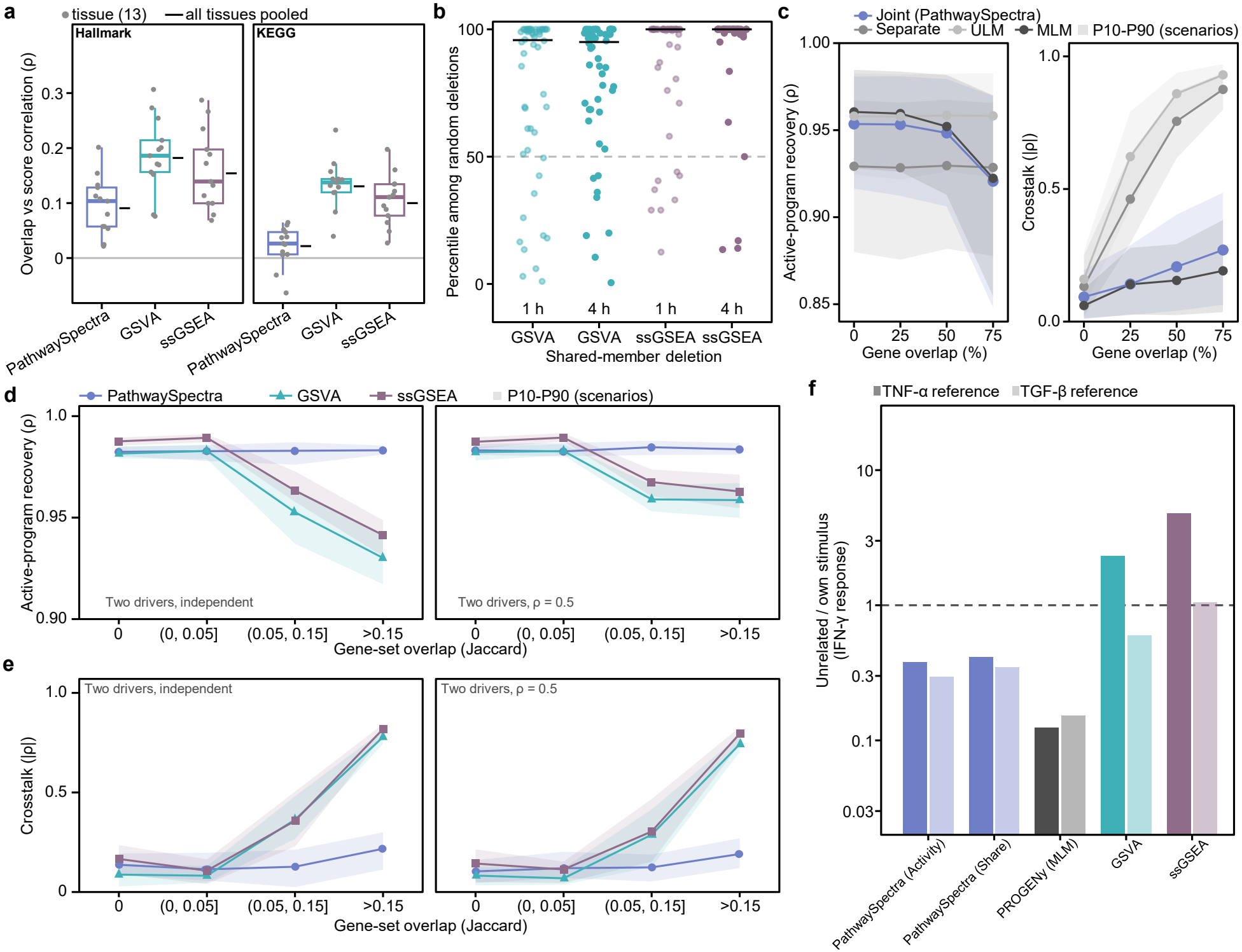
Crosstalk of scoring methods and linear models in the presence of shared genes. **a**, Spearman ρ between gene overlap (Jaccard index) and the absolute Pearson correlation of pairwise pathway scores in 13 tissues of LPS-challenged mice, for Hallmark (left) and KEGG (right). Each point is one tissue, and the short black line to the right of each box shows the value for the 13 tissues pooled. **b,** Effect of removing genes shared with the target pathway on the score difference between stimulated and control cells, for GSVA and ssGSEA in HEK293 data. Each value is the percentile of the resulting change among 200 random removals of the same number of genes. Black lines show medians. **c,** Target response and crosstalk for separate fitting, joint fitting, ULM and MLM in the simulation with one pathway activated. **d,e,** Simulation in which both pathways are activated by independent (left) or correlated (ρ = 0.5, right) input signals. d, Spearman ρ between each pathway score and its own input signal. e, Absolute partial Spearman correlation of each pathway score with the other pathway’s input signal, controlling for its own input. **f,** Unrelated/own stimulus ratios of the IFN-γ response for PathwaySpectra (Activity and Share), PROGENy (MLM), GSVA and ssGSEA, with the TNF-α (dark) or TGF-β (light) endpoint as the reference. In c to e, lines show means and bands span the 10th to 90th percentiles. Boxes in a show medians and interquartile ranges, with whiskers extending to the most extreme observations within 1.5 times the interquartile range.

**Extended Data Fig. 3.**
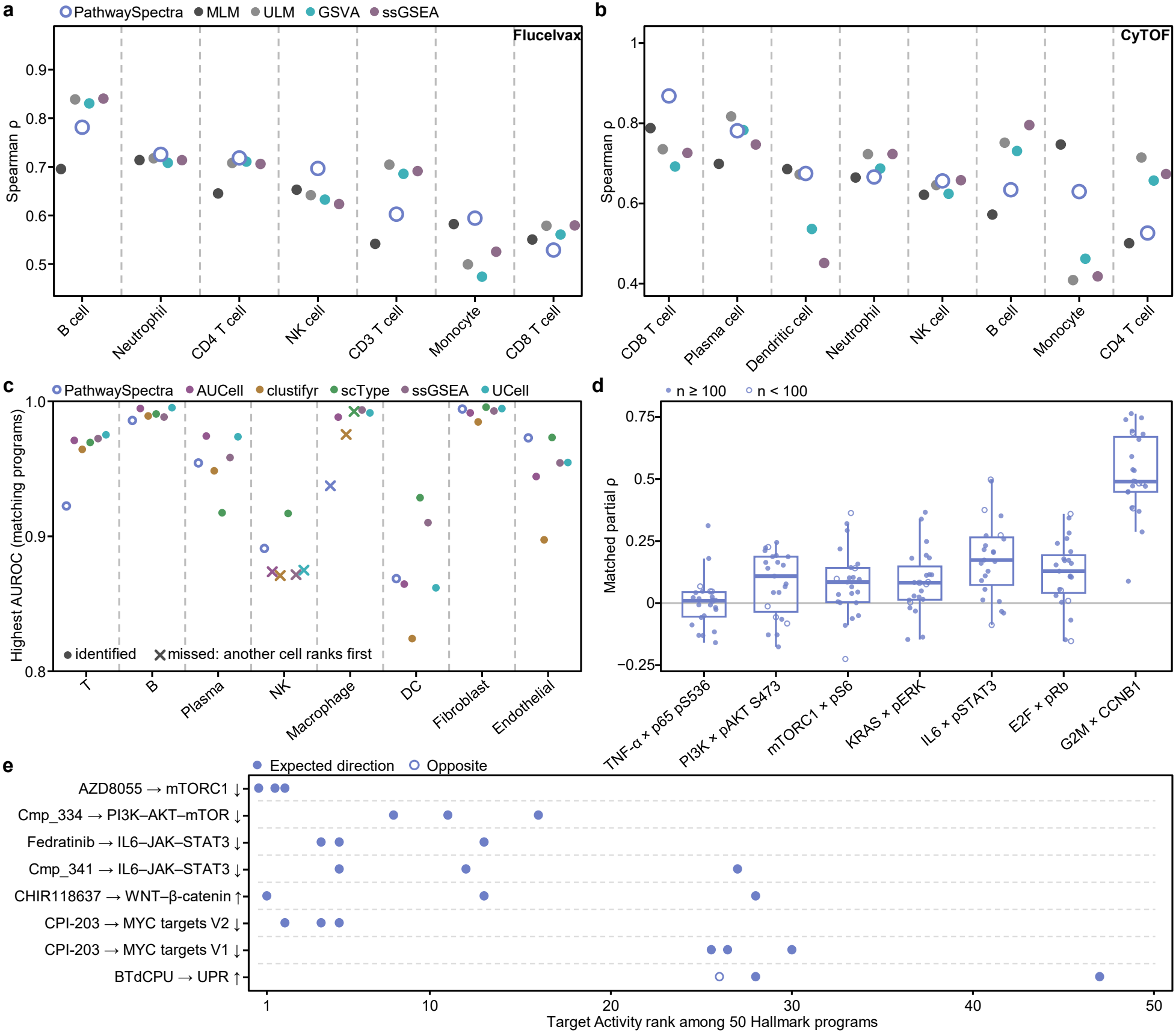
Evaluation by cell type, partial correlations with proteins and ranks of drug target pathways. **a,b**, Spearman correlations between measured cell composition and the outputs of PathwaySpectra, MLM, ULM, GSVA and ssGSEA with the same 60 blood cell signatures for each of 7 cell types in the Flucelvax cohort (a) and 8 cell types in the mass cytometry cohort (b). **c,** Highest AUROC among the prespecified matching programs for each of the 8 cell types in basal cell carcinoma. A cross indicates that a program outside the matching set matched or exceeded this value. **d,** Partial Spearman correlations between programs and their corresponding proteins or phosphoproteins for 7 prespecified pairs in 23 TCGA cancer types, controlling for leukocyte fraction. Of 161 combinations, 129 are positive. Filled points indicate cancer types with at least 100 paired patients and open points indicate those with fewer than 100. **e,** Target pathway ranks among the 50 Hallmark pathways by absolute Activity change at the highest dose (10 µM) in DRUG-seq data from U2OS cells, for the 8 pairs of drug and target pathway in each of the 3 batches. Filled points indicate a change in the expected direction, and open points indicate a change in the opposite direction. Boxes in d show medians and interquartile ranges, with whiskers extending to the most extreme observations within 1.5 times the interquartile range.

**Extended Data Fig. 4.**
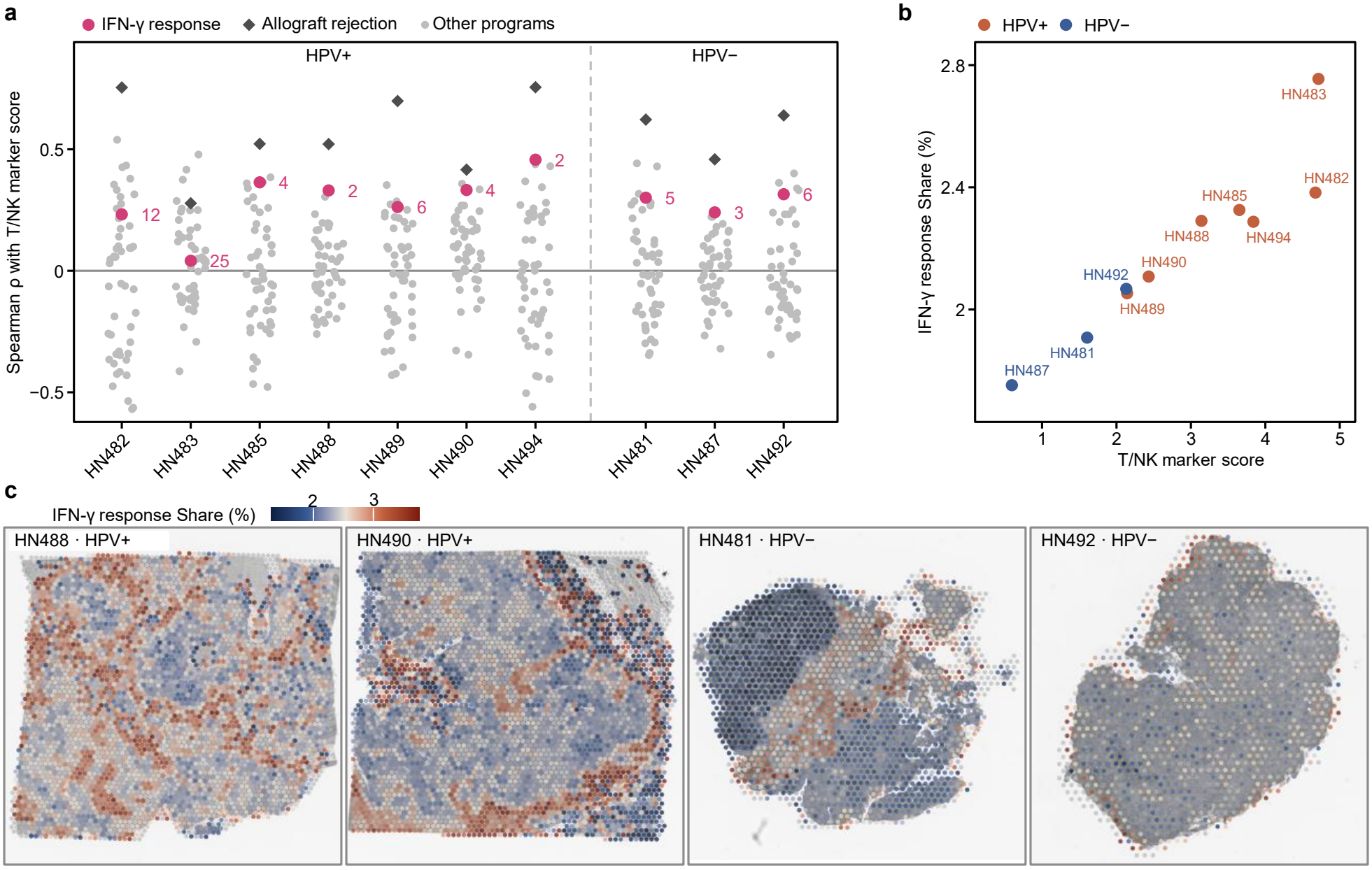
Share of the IFN-γ response and T/NK marker scores in head and neck squamous cell carcinoma sections. **a**, Spearman correlations between the Share of each Hallmark pathway and the T/NK marker score across all evaluable spots in each of 10 Visium sections, grouped by HPV status. Magenta points mark the IFN-γ response, with numbers giving its rank among the 50 pathways. Dark diamonds mark allograft rejection, which shares 5 genes with the T/NK marker gene set. **b,** Scatter plot of the median T/NK marker score and the median Share (%) of the IFN-γ response in each section. Each point is one section, colored orange for HPV-positive and blue for HPV-negative. **c,** Spatial distribution of the Share of the IFN-γ response in 4 sections. For each HPV group, the 2 sections shown are those whose correlation in a was closest to the group median. The background is the H&E image, and gray marks the 5% of spots with the lowest total Activity of known programs.

**Extended Data Fig. 5.**
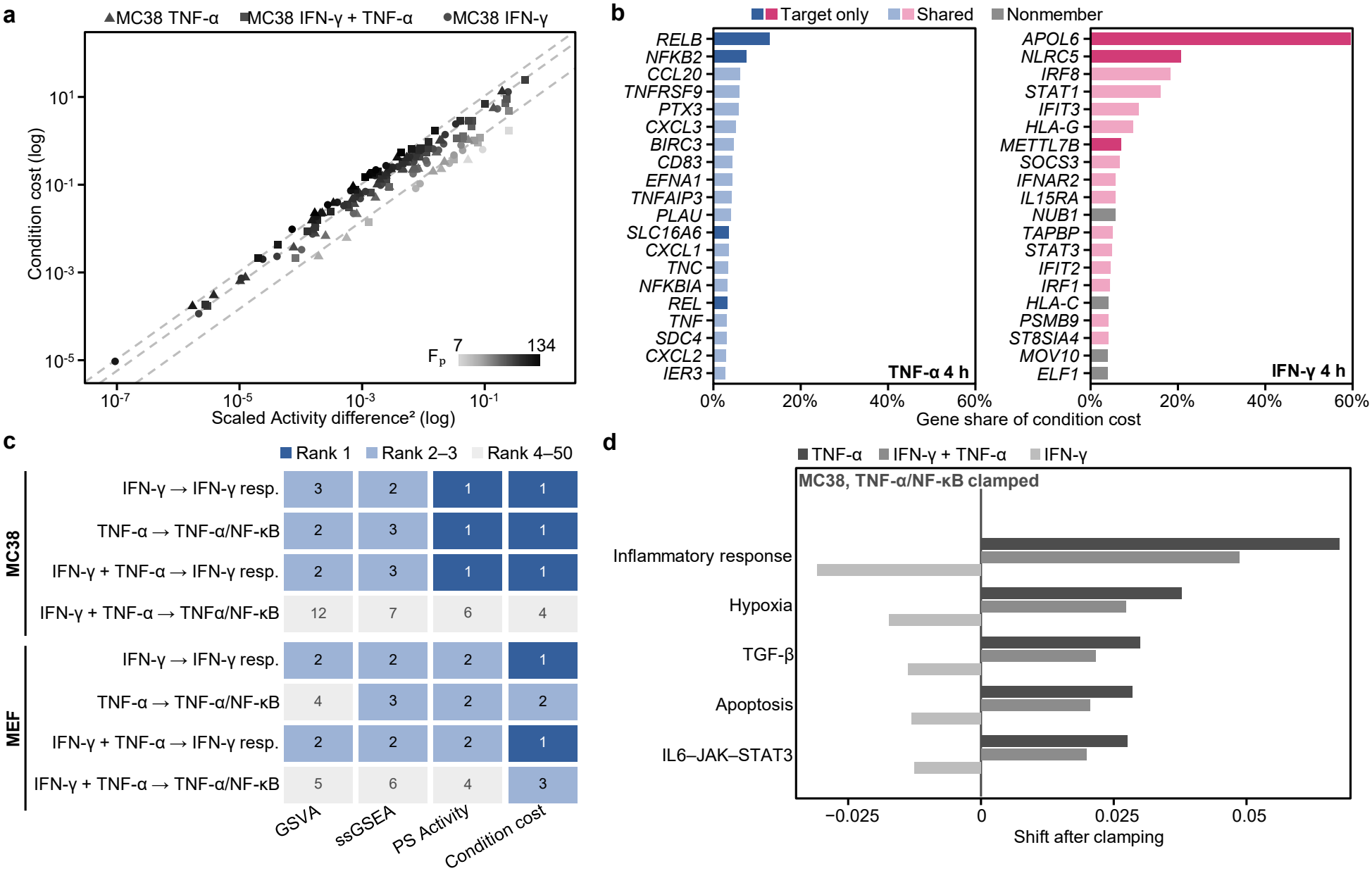
Proportionality, target pathway ranks and decomposition of condition cost. **a**, Scatter plot of 50 pathways under each of 3 stimulations in MC38 cells. The horizontal axis is the squared difference in mean Activity between groups divided by the sum of the reciprocals of the two group sizes. The vertical axis is condition cost. Both axes use log scales. Gray level shows Fₚ of each pathway (a measure of the part of the pathway that other components cannot replace), and dashed lines correspond to the 10th, 50th and 90th percentiles of Fₚ. **b,** The 20 genes contributing most to the condition cost of the target pathway after HEK293 cells were stimulated with TNF-α or IFN-γ for 4 h. Genes unique to the target pathway among the 50 Hallmark pathways are shown in dark, shared genes in light and nonmember genes in gray. **c,** Target pathway ranks given by GSVA, ssGSEA, PathwaySpectra Activity and condition cost in MC38 cells and mouse embryonic fibroblasts, with one target pathway under each single stimulation and two under combined stimulation. **d,** Change in the Activity difference of other programs between groups (stimulated minus control) after TNF-α/NF-κB is constrained in MC38 cells. The 5 known programs with the largest increase under TNF-α alone are shown for all 3 stimulation conditions.

**Extended Data Fig. 6.**
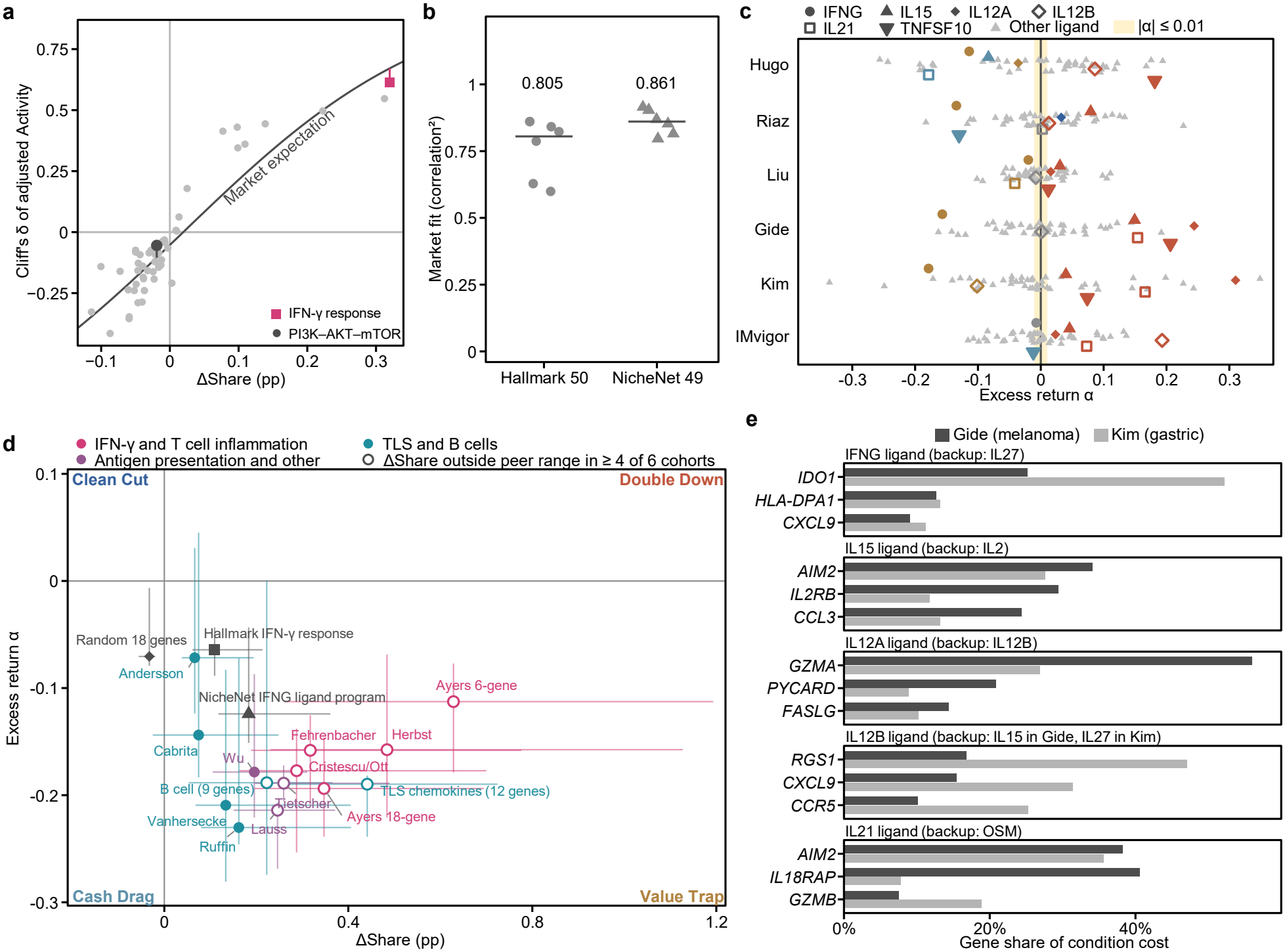
Market fit, robustness of α and gene contributions to condition cost in immunotherapy cohorts. **a**, Hallmark pathways in the Gide cohort by ΔShare and observed response association. The curve is the market expectation, and vertical segments mark α for the IFN-γ response and PI3K-AKT-mTOR signaling. **b,** Market fit of the Hallmark and NicheNet dictionaries in each cohort, with medians as horizontal lines. **c,** α of each NicheNet ligand program in 6 cohorts. IFNG and the five programs in the Double Down quadrant in at least half of the cohorts are colored by quadrant. Filled symbols mark programs in the same quadrant in more than half, and open symbols mark those in exactly half. **d,** ΔShare and α after the IFN-γ response was replaced in turn with 14 literature signatures or one set of 18 random genes, shown as medians across 6 cohorts with interquartile ranges. Open points mark signatures whose ΔShare lay outside the range of the other Hallmark pathways (peer range) in at least 4 cohorts. TLS, tertiary lymphoid structure. **e,** Genes with the largest κ_g_/κ for the IFNG, IL15, IL12A, IL12B and IL21 ligand programs in the Gide melanoma cohort and the Kim gastric cancer cohort, showing the 3 genes with the highest mean fraction among those in the top 15 of both cohorts. Parentheses give the top backup program, listed separately when it differed between the two cohorts. All comparisons are responders relative to nonresponders.

